# Why Summary-Statistic-Based Models Lead in Perturbation Prediction: Data Heterogeneity and Cross-Context Similarity

**DOI:** 10.64898/2026.12.25.776748

**Authors:** Shuyu Guo, Xiaoning Qi, Haoran Wang, Wenxuan Tong, Haijing Jin, Qiuyi Li, Xin Li

**Affiliations:** State Key Laboratory of Organ Regeneration and Reconstruction, Institute of Zoology, Chinese Academy of Sciences, Beijing 100101, China; University of Chinese Academy of Sciences, Beijing 100049, China; Beijing Institute for Stem Cell and Regenerative Medicine, Beijing 100101, China; Zhongguancun Academy, Beijing, China; Zhongguancun Institute of Artificial Intelligence, Beijing, China; Vitaura (Beijing) Technology Co., Ltd., Beijing, China; Beijing Institute of Technology, Beijing 100081, China

## Abstract

Predicting cellular responses to perturbations across diverse cellular contexts is a central goal of AI virtual cell modelling. Scaling training data and model capacity is expected to help these models capture underlying regulatory mechanisms. However, the models that currently lead perturbation-prediction benchmarks and the Virtual Cell Challenge follow a different strategy, taking summary statistics of measured responses in other cellular contexts, namely pseudobulk expression changes and differential-expression statistics, directly as inputs. To examine the basis of this advantage, we analysed the heterogeneity and the similarity of the data, and what these models learn from them. Perturbations measured on different sequencing platforms shared few differentially expressed genes within the same cell line (mean Jaccard index < 0.1), and cross-platform data reduced predictive performance when introduced at either evaluation or training. Decomposing responses in held-out cell lines showed that existing models recover the component shared across cell lines well (r up to 0.95) but predict the cell-line-specific residual poorly (partial correlation ≤ 0.18). When both cell lines and perturbations were unseen, a similarity-based transfer method with eight learnable parameters matched state-of-the-art models across 13 evaluation metrics. Together, these findings suggest that similarities in perturbation responses across cellular contexts can largely account for high benchmark performance on current leading models, whereas data heterogeneity and batch effects may constrain the learning of context-specific effects. Advancing virtual cell models beyond this limitation requires more consistent perturbation measurements and the integration of multimodal biological information.

## Introduction

Perturbations reveal gene function by showing how targeted interventions alter cellular states, and Perturb-seq has extended this approach to thousands of perturbations at single-cell resolution^1–4^. Yet the same perturbation can elicit different responses depending on cell identity, tissue environment and disease state, and the resulting space of perturbation–context combinations is too large to explore experimentally. Computational models are therefore needed to predict responses in contexts that have not been measured, with potential benefits for precision medicine and drug discovery. The ambition behind such models, often described as virtual cells, goes beyond filling in missing measurements: they are meant to capture the biological mechanisms that determine how a cell responds^5^. As training data and models grow in scale, the hope is that they will come to represent cellular regulation in ways that extend beyond our current understanding.

Many efforts towards this goal have relied on deep learning. These models typically take the control state of the target cells and the identity of the perturbation as inputs and predict the perturbed expression profile, so the regulatory relationships linking the two must be learned during training. CPA composes perturbation and covariate effects additively in a shared latent space^6^; GEARS propagates perturbation effects over a gene interaction network^7^; scGPT and scFoundation build on representations pretrained on large single-cell corpora^8,9^; State and Stack model perturbation responses at the cell-population level^10,11^; and Lingshu-Cell uses masked discrete diffusion to generate perturbation-conditioned single-cell transcriptomic profiles^12^. However, the added complexity of such models has not translated into a consistent advantage. Ahlmann-Eltze et al. found that none of the seven deep-learning models they tested outperformed deliberately simple baselines, including linear models^13^. Miller et al. subsequently showed that several commonly used metrics are poorly calibrated, and that deep-learning models can outperform such baselines when well-calibrated metrics are used^14^. Even in that study, however, performance varied substantially across metrics. Whether deep learning offers a robust advantage in perturbation prediction has therefore remained unresolved.

While this debate continued, a different class of models moved to the top of perturbation-prediction benchmarks. In addition to the target cell line and perturbation identity, these models explicitly take as inputs summary statistics of responses already measured in other cellular contexts, such as pseudobulk expression changes, log fold changes and differential-expression *P* values. We refer to them as summary-statistic-based models (SSBMs), and to models that do not receive such summaries as target-input-based models (TIBMs). Recent SSBMs include PIE^15^, Rhaister-O^16^, CellGemma^17^ and approaches built on tabular in-context learners^18^, and the highest-scoring models in our comparison all belong to this class (Fig. 1a). The same strategy prevailed in the 2026 Virtual Cell Challenge, where the winning method, CellularAI, and both runners-up built on responses already measured in other cell lines^19^. Notably, even the simplest SSBM, the perturbation-mean baseline, which averages the measured responses to the same perturbation across other cell lines, scores higher than every TIBM in our comparison (Fig. 1a). Because SSBMs range from this simple average to large pretrained transformers, their advantage is difficult to attribute to any particular architecture. What they share instead is direct access to measured responses. This raises two linked questions: why do SSBMs perform so well, and why have TIBMs struggled to surpass simple baselines?

**Figure 1.**
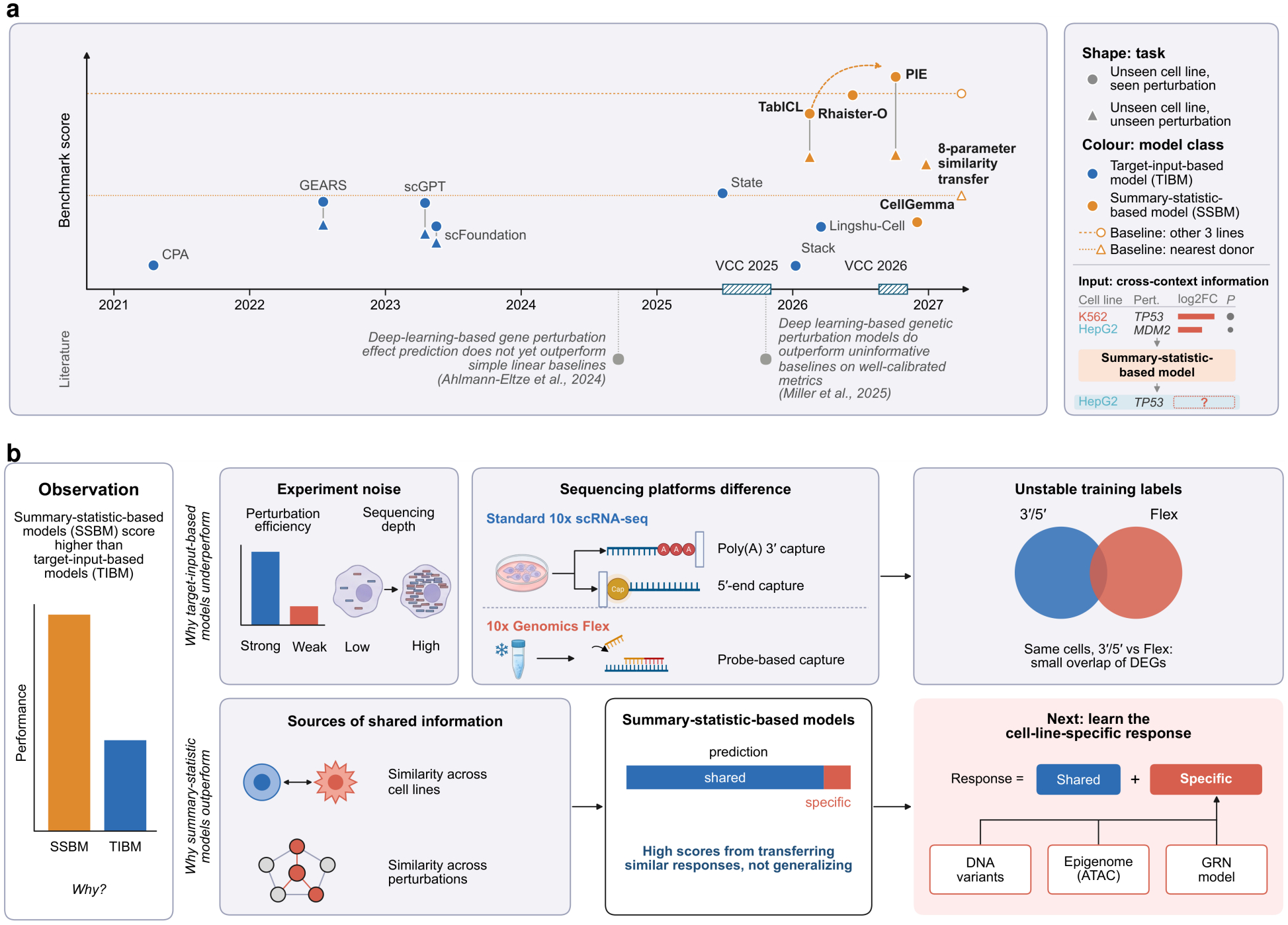
| Data heterogeneity hinders learning, while shared response patterns improve benchmark scores for summary-statistic-based models. **a**, Benchmark score of published models against public release date, with the two Virtual Cell Challenge windows marked on the time axis. The score is the mean of six PIE metrics × 100 (binary AUPRC, Jaccard index of significant genes, direction match, Spearman correlation of DEG number and of log₂FC, and the L1 discrimination score; Methods). Symbol shape gives the task and colour the model class, as keyed in the figure. The dashed lines are the matching baselines, which transfer measured responses without fitting a model: for seen perturbations, the mean of that perturbation’s responses in the other three cell lines; for unseen perturbations, the mean response of the nearest cell line. The 8-parameter similarity transfer is introduced here (Fig. 4c). **b**, Rationale of this study: unstable labels may limit what models can learn, and response information shared across cell lines and perturbations may explain the high scores of summary-statistic-based models (SSBM; TIBM, target-input-based models).

Because data are the foundation of any such model, we looked for answers in the data themselves. Two properties of perturbation data may help explain the contrast. The first is heterogeneity. Datasets differ in sequencing platform, sequencing depth and batch conditions^20^, perturbation modality^21^ and perturbation dose^1,22,23^, and this variation may obscure the context-specific regulatory relationships that models need to learn. Sequencing platforms warrant particular attention: both editions of the Virtual Cell Challenge used data generated with the 10x Genomics Flex assay, whereas many public Perturb-seq datasets were generated using 10x Genomics 3′ gene expression assays, and we observed that cross-platform prediction could substantially reduce performance. The second property is similarity. The same perturbation may elicit similar responses across cell lines, and functionally related perturbations may induce similar responses within a cell line. Heterogeneity may thus make regulatory mechanisms harder to learn, whereas similarity may make them less necessary for accurate prediction: an SSBM that receives measured responses directly can exploit these similarities, whereas a TIBM must recover the same information through training. If so, high benchmark scores may reflect effective statistical transfer across contexts rather than progress towards the mechanistic understanding that motivates virtual cell modelling.

To test these ideas, we start from the characteristics of the data, then examine how they affect models, and finally ask what information the models have learned (Fig. 1b). We first show that the same perturbation in the same cell line yields largely different sets of differentially expressed genes on different sequencing platforms, and that changing the platform of the training data can impair generalisation without a corresponding change in training loss. We then decompose perturbation responses into shared and cell-line-specific components and find that existing models predominantly capture the shared component, with limited ability to predict cell-line-specific responses; some high-performing models also rely heavily on measured responses from biologically similar cell lines. Third, we develop a similarity-based transfer approach with only eight learnable parameters. Even when both the cell line and the perturbation are unseen during training, this approach performs comparably to state-of-the-art models. Together, our findings suggest that data heterogeneity can constrain model generalisation, whereas shared response patterns enable effective statistical transfer. Strong benchmark performance may therefore coexist with a limited ability to predict the context-specific responses that virtual cell models are ultimately meant to capture.

## Results

### Sequencing platform differences affect perturbation measurements and prediction performance

Unlike biological differences between datasets, the sequencing platform is a source of bias introduced by experimental design, and one that can be chosen when data are generated or assembled for training. We therefore focused on platform effects; other sources of heterogeneity, including sequencing depth, gene detection, knockdown efficiency and the spread of CRISPRi repression to neighbouring genes, are examined in Supplementary Fig. 1 and Supplementary Experimental Results A.1 and A.2. Notably, such spread means that a nominally single-gene perturbation may in effect perturb two or more genes.

To test whether platforms yield different responses to the same perturbation, and whether such differences affect model training and evaluation, we assembled two cross-platform pairs of perturbation datasets: K562 data from Replogle^3^ (3′) and VIPerturb-seq^24^ (Flex), and CD4⁺ T-cell data from the Marson laboratory^2,25^ (Flex and 5′, hereafter CD4⁺ T Flex and CD4⁺ T 5′; Table 1). The two datasets in each pair also differ in other respects, such as donor and stimulation state. In the CD4⁺ T data, however, DEG sets agreed less between platforms than within a platform across the conditions we examined, indicating that within-platform variation alone does not explain the low cross-platform agreement (Supplementary Fig. 2a, b; Supplementary Experimental Results A.3).

**Table 1.** CRISPRi Perturb-seq datasets used in this study. All datasets were re-processed from the authors’ released count matrices with one procedure: cells with ≥ 2,000 UMIs and ≥ 2,000 detected genes (and < 20% mitochondrial reads where recorded) were retained, and perturbations with ≥ 30 remaining cells were analysed. All values in the table were calculated after this filtering, and the number of perturbations is the number retained. Numbers of DEGs per perturbation (median and mean) were computed with gpudge 0.7.0, comparing each perturbation with all control cells (FDR < 0.05, no |log₂FC| threshold). UMIs and detected genes are medians over the retained cells, counted on each dataset’s own genes. Median target log₂FC is the gpudge estimate for the perturbed gene itself. Pert., perturbation.

| **Dataset** | **Cell type** | **Perturbations after filtering** | **DEGs per pert., median (mean)** | **Median UMIs** | **Median detected genes** | **Median target log<sub>2</sub>FC** | **Library / platform** |
|---|---|---|---|---|---|---|---|
| Replogle K562 (Replogle 2022) | K562 (CML) | 1,967 | 61 (551) | 13,340 | 3,638 | −2.64 | 10x 3′ |
| Replogle RPE1 (Replogle 2022) | RPE1 | 1,990 | 390.5 (786) | 12,096 | 3,470 | −3.58 | 10x 3′ |
| Nadig HepG2 (Nadig 2025) | HepG2 (hepatocellular) | 1,806 | 44.5 (578) | 15,658 | 4,053 | −3.29 | 10x 3′ |
| Nadig Jurkat (Nadig 2025) | Jurkat (T-cell leukaemia) | 2,104 | 65.5 (299) | 10,275 | 3,437 | −3.16 | 10x 3′ |
| VCC2025 H1 (Arc Institute 2025) | H1 hESC | 150 | 2,204 (2,998) | 53,912 | 8,761 | −4.35 | 10x Flex |
| CD4<sup>+</sup> T Flex (Marson lab; Zhu 2026) | CD4<sup>+</sup> T cell (resting, 4 donors) | 11,795 | 61 (122) | 7,818 | 3,612 | −2.88 | 10x Flex |
| VIPerturb K562 (Bradu 2026) | K562 (CML) | 5,284 | 54 (70) | 15,041 | 5,328 | −1.45 | 10x Flex |
| CD4<sup>+</sup> T 5′ (Marson lab; GSE278572) | CD4<sup>+</sup> T cell (Teff, resting) | 28 | 200.5 (550) | 7,670 | 2,891 | −0.95 | 10x 5′ (Perturb-CITE-seq) |

The number of DEGs differed between platforms: in K562, 227.8 DEGs per perturbation with 3′ and 40.3 with Flex; in CD4⁺ T cells, 1,903.2 with Flex and 394.6 with 5′ (Fig. 2a). Shared DEGs made up only 2.6% (K562) and 7.5% (CD4⁺ T) of the union (Fig. 2b), so the two platforms called largely different gene sets. However, these shared DEGs were highly concordant in direction (96.1% and 88.8%; Fig. 2c) and captured the strongest responses: their median |log₂FC| ranked at the 81st–93rd percentile in the other platform, compared with the 40th–53rd percentile for platform-specific DEGs (Supplementary Fig. 3a). Thus, although the overlap between platforms was small, the shared DEGs agreed in direction and were concentrated in strong responses.

**Figure 2.**
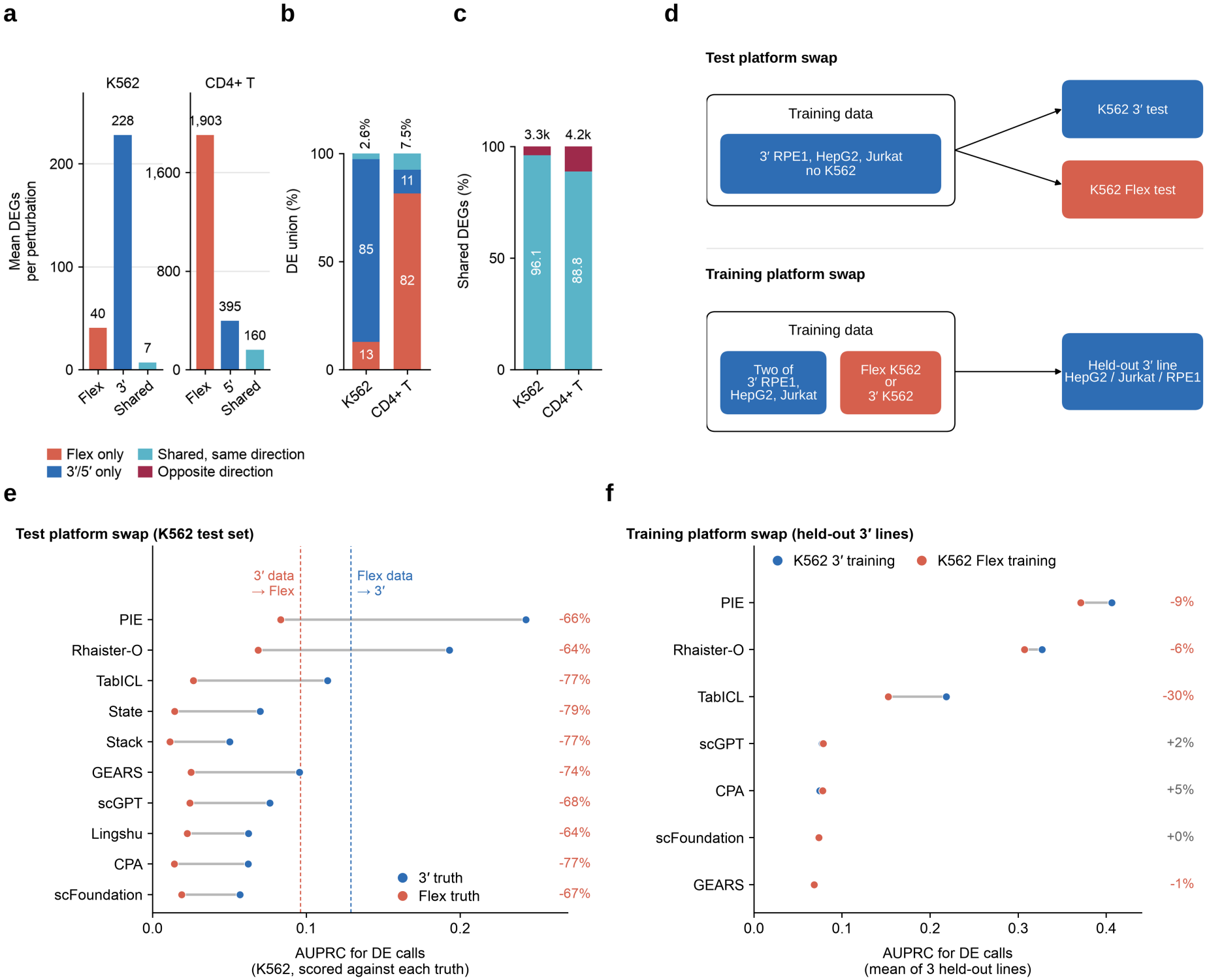
**| Differences between sequencing platforms are associated with discordant DE labels within the same cell line and reduced model performance. a–c**, Cross-platform comparison in K562 (VIPerturb Flex versus Replogle 3′, 477 shared perturbations) and CD4⁺ T cells (CD4⁺ T Flex versus CD4⁺ T 5′, 26 shared targets): mean number of DEGs per perturbation (**a**), composition of the merged DEG set (**b**) and direction concordance of shared DEGs (**c**). **d**, Design of the two swaps; 3′ data are K562 and RPE1 (Replogle et al.) and HepG2 and Jurkat (Nadig et al.), and Flex data are K562 (VIPerturb). **e**, Test-platform swap: AUPRC of 10 models on 249 shared perturbations and 1,422 genes, scored against the DE labels of each platform. Right-hand percentages give the relative AUPRC change, 100 × (Flex truth − 3′ truth)/3′ truth. **f**, Training-platform swap: AUPRC for DE calls after replacing the K562 3′ training data with Flex data for the same perturbations, averaged over the three held-out 3′ cell lines.

Next, we tested whether DEG detection showed a platform preference. Platform preference in DEG detection was associated with probe design and gene features: Flex-preferred genes had more probe pairs, were longer, and had lower exon density and shorter mRNA half-lives (Supplementary Fig. 3b, c; Supplementary Experimental Results A.4).

Having established that sequencing platforms can alter DEG labels, we next investigated whether platform differences also affect model evaluation and training. To disentangle these effects, we independently switched the platform of the K562 data either in the evaluation ground truth or in the training set (Fig. 2d).

On the evaluation side, we scored 10 models on 249 shared perturbations and 1,422 genes, using DEGs from K562 3′ (Replogle) or Flex (VIPerturb) as ground truth (Fig. 2e). All 10 models had a lower AUPRC against Flex than against 3′, with relative decreases of 64–79%. For example, the AUPRC of PIE decreased from 0.243 to 0.083 (−66%). Cross-platform prediction of DE labels also yielded low AUPRCs of approximately 0.10–0.13 (Fig. 2e, dashed lines), indicating that the labels themselves differ substantially between platforms.

To assess the effect of the sequencing platform during training, we replaced the K562 3′ data in each model’s training set with Flex data for the same perturbations, kept all other settings fixed, and evaluated the models on the three held-out 3′ cell lines, HepG2, Jurkat and RPE1 (Fig. 2f). This replacement mainly reduced the performance of the higher-ranked models. Mean DE AUPRC decreased by 8.7% for PIE (0.406 to 0.371), 6.2% for Rhaister-O (0.327 to 0.307) and 29.8% for TabICL (0.218 to 0.153), with a decrease observed in eight of the nine model–cell-line comparisons. However, this performance loss was not apparent during training, as PIE’s final training loss changed only slightly, from 0.603 to 0.624 (Supplementary Fig. 4). Lower-ranked models, including GEARS, scGPT, CPA and scFoundation, changed by −0.6% to +4.5%, but their AUPRC values were already close to chance level, approximately 0.07, leaving little room for further decline. Together, these results show cross-platform discrepancies reduce predictive performance both when introduced at evaluation (Fig. 2e) and when introduced into a single training cell line (Fig. 2f), with the largest losses observed for the top performing models.

### Current models predict the shared response better than the cell-line-specific response

To determine whether the models primarily relied on information transferred across cell lines, we evaluated previously observed perturbations in held-out cell lines using the 638 perturbations measured in all four Replogle–Nadig cell lines (HepG2, Jurkat, K562 and RPE1; Fig. 3a). Responses to the same perturbation were correlated across cell lines and shared a substantial proportion of frequently observed DEGs (Fig. 3c). We then tested the genes most frequently identified as DE in each cell line for GO Biological Process enrichment. The two epithelial cell lines, HepG2 and RPE1, showed convergence in DNA metabolism and cell-cycle regulation, sharing 19 enriched terms. By contrast, the two suspension cell lines showed no similarly shared programme. K562 was enriched for amino-acid transport, whereas Jurkat was enriched for the unfolded-protein response and sterol biosynthesis (Supplementary Fig. 5).

**Figure 3.**
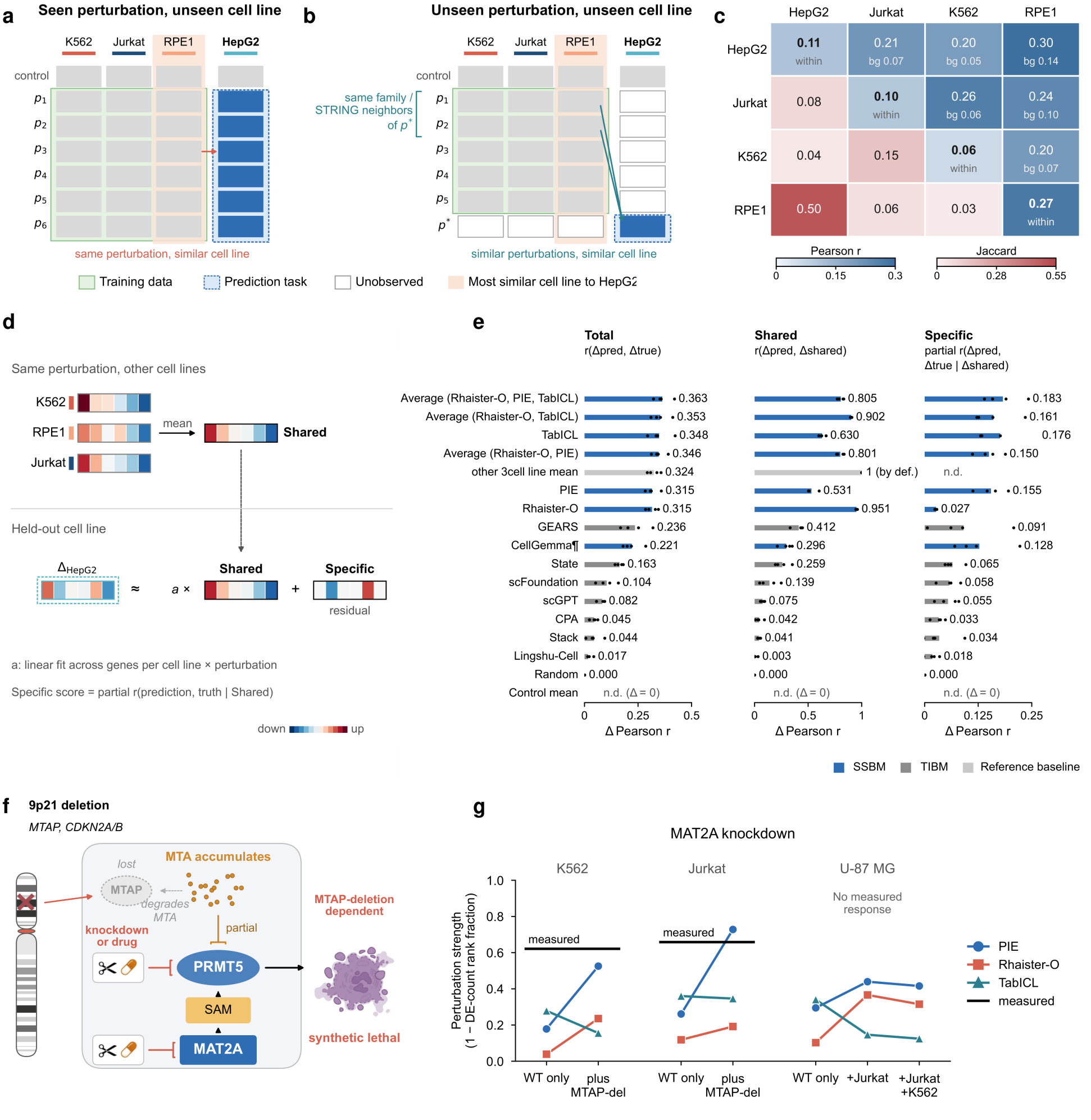
| Current models predict the response shared across cell lines more accurately than the cell-line-specific residual. a–e use the 638 perturbations shared by the four Replogle–Nadig cell lines; Δ is the difference in mean log1p expression between perturbed and control cells. **a**, **b**, The two unseen-cell-line tasks, with seen (**a**) and unseen (**b**) perturbations. **c**, Mean Pearson *r* of response Δ between cell lines (upper triangle); mean Pearson *r* between different perturbations within the same cell line (diagonal, within); and Jaccard index of the top-100 frequent DEGs (lower triangle). **d**, Decomposition of a held-out response into the shared component, the mean of the other three cell lines, and the specific residual. **e**, Overall correlation, correlation with the shared response and specific partial correlation; bars are four-fold means and dots individual folds, ordered by unrounded Total. **f**, MTAP deletion, PRMT5/MAT2A and synthetic lethality. **g,** Relative rank of the number of predicted MAT2A DEGs using only MTAP-wild-type donors (RPE1 and HepG2) or after adding MTAP-deleted donors. The added donor is Jurkat for K562 queries and K562 for Jurkat queries. U-87 MG queries additionally compare the addition of Jurkat alone with Jurkat plus K562. Black lines show the measured rank for K562 and Jurkat; no measured perturbation response was available for U-87 MG.

Given the extent of this shared signal in the data, we next examined how much of each model’s predictive performance could be attributed to shared and cell-line-specific response components. For each perturbation, we defined the shared response as the mean measured response across the other three cell lines. We removed the contribution of this shared response from both the measured and predicted responses by linear regression. The resulting residuals represented cell-line-specific components, and the correlation between the measured and predicted residuals was used to define the specific partial correlation (Methods; Fig. 3d). These cell-line-specific components showed biologically interpretable response patterns (Supplementary Experimental Results A.5).

We found that models predominantly captured shared response patterns, with limited ability to predict cell-line-specific components. For example, Rhaister-O achieved strong overall predictive performance and correlated highly with the shared response (*r* = 0.951), but its specific partial correlation was only 0.027. PIE and TabICL achieved shared-response correlations of 0.531 and 0.630, respectively, alongside higher specific partial correlations of 0.155 and 0.176 (Fig. 3e). These results indicate that models with similar overall accuracy can rely on markedly different balances of shared versus specific signal, yet all showed limited ability to predict cell-line-specific responses. We further observed that both the correlations and the corresponding partial correlations increased with perturbation response strength (Supplementary Fig. 6k–n and Supplementary Fig. 7b, respectively), possibly because noise exerted a greater relative influence on weaker responses. Measurement noise alone, however, did not set this limit: splitting the cells of each perturbation into random halves gave a reproducibility ceiling for the cell-line-specific residual of 0.60 on average (0.51–0.74 across the four cell lines), rising from 0.26 for perturbations with fewer than 10 DEGs to 0.87 for those with at least 1,000 (Supplementary Fig. 7a, b). The specific partial correlations of the models therefore reached less than 30% of what a perfect prediction could attain against this ground truth.

Given the differences in model performance across response components, we asked whether simply combining their predictions would improve performance. Rhaister-O and PIE each fell below the perturbation-mean baseline on their own, yet their average exceeded both models by 9.8% and the baseline by 6.8%, and did so in all four folds. Adding TabICL raised the gain over the baseline to 12.0%, making the three-model average the top-ranked method in both overall correlation and specific partial correlation (0.183), and averages of Rhaister-O and PIE ranked first in all three groups of extended metrics (Supplementary Fig. 8). These gains reflect complementarity between shared- and specific-response capture, while underscoring that the cell-line-specific component remains the primary bottleneck – and the largest opportunity – for further improvement.

Having established that models predominantly captured shared responses, we next asked whether individual training cell lines contributed equally to prediction. For PIE, removing the training cell line most similar to the held-out cell line consistently produced the largest decline in predictive performance. The same pattern was observed in at least half of the folds for the other models (Supplementary Fig. 6a–j). This suggests that biologically similar cell lines are particularly important sources of transferable response information.

Together, these analyses reveal that the predictive performance of existing models largely reflects their ability to transfer shared response patterns across cell lines, particularly between biologically similar contexts. Predicting how individual cell lines deviate from these shared response patterns remains the primary bottleneck and offers the greatest opportunity for further improvement.

### Predicted MAT2A response depends on which training cell lines are included

To examine the extent to which models rely on cross-cell-line response transfer rather than learning context-specific biological responses, we used the MTAP–MAT2A synthetic-lethal relationship as an example. MTAP loss causes MTA accumulation and partial PRMT5 inhibition, increasing cellular dependence on MAT2A to sustain residual PRMT5 activity. U-87 MG, a glioblastoma cell line with a reported CDKN2A deletion at 9p21, was also included as a test cell line in the 2026 Virtual Cell Challenge, where it had the lowest median score across final entries^19^.

We compared MAT2A predictions from models trained exclusively on MTAP-wild-type cell lines (RPE1 and HepG2) with those additionally including an MTAP-deleted cell line (Jurkat; Fig. 3f, g), ranking the predicted response strength of MAT2A (by predicted DEG count) among all test perturbations. Adding the MTAP-deleted donor raised the MAT2A percentile in all three query cell lines for both PIE and Rhaister-O: for PIE from the 18th, 26th and 29th to the 53rd, 73rd and 44th percentiles in K562, Jurkat and U-87 MG, respectively, and for Rhaister-O from the 4th, 12th and 10th to the 24th, 19th and 37th percentiles. TabICL did not show this increase: MAT2A stayed similar for Jurkat (36th to 35th percentile) and fell for K562 and U-87 MG (28th to 16th and 34th to 15th). However, adding a donor reduced TabICL’s median predicted DEG count across all perturbations by 87–93% (from 427, 228 and 496 to 54, 28 and 36), so this decrease probably reflects a calibration problem in its predicted DEG calls rather than a MAT2A-specific effect.

Thus, PIE and Rhaister-O appeared to rely on response information transferred from training cell lines with matching genetic backgrounds, rather than inferring this context-specific vulnerability from the target cell’s baseline state.

### Cross-perturbation similarity supports prediction of jointly unseen perturbations and cell lines

Given that existing models predominantly capture shared responses and draw heavily on similar cell lines, we next investigated the extent to which similarity-based transfer alone could account for their predictive performance. Specifically, we evaluated whether measured responses could be transferred across similar perturbations without explicitly modeling cellular state or regulatory mechanisms. We assessed this approach under a joint generalisation setting in which both the target cell line and the perturbation were unseen during training.

We first examined the similarity between perturbations within a cell line. Although the mean pairwise response correlation across different perturbations was low (Fig. 4a), hierarchical clustering in HepG2 revealed strong local structure. Among the 684 perturbations with at least 50 DEGs after excluding the target gene, clustering identified 31 clusters encompassing 303 perturbations (Fig. 4b). For each perturbation, its most similar neighbour was a high-confidence STRING interactor in 46% of cases and belonged to the same HGNC gene family in 32% of cases, compared with 3.3% and 2.5%, respectively, for random pairs^26,27^ (Supplementary Fig. 9a).

**Figure 4.**
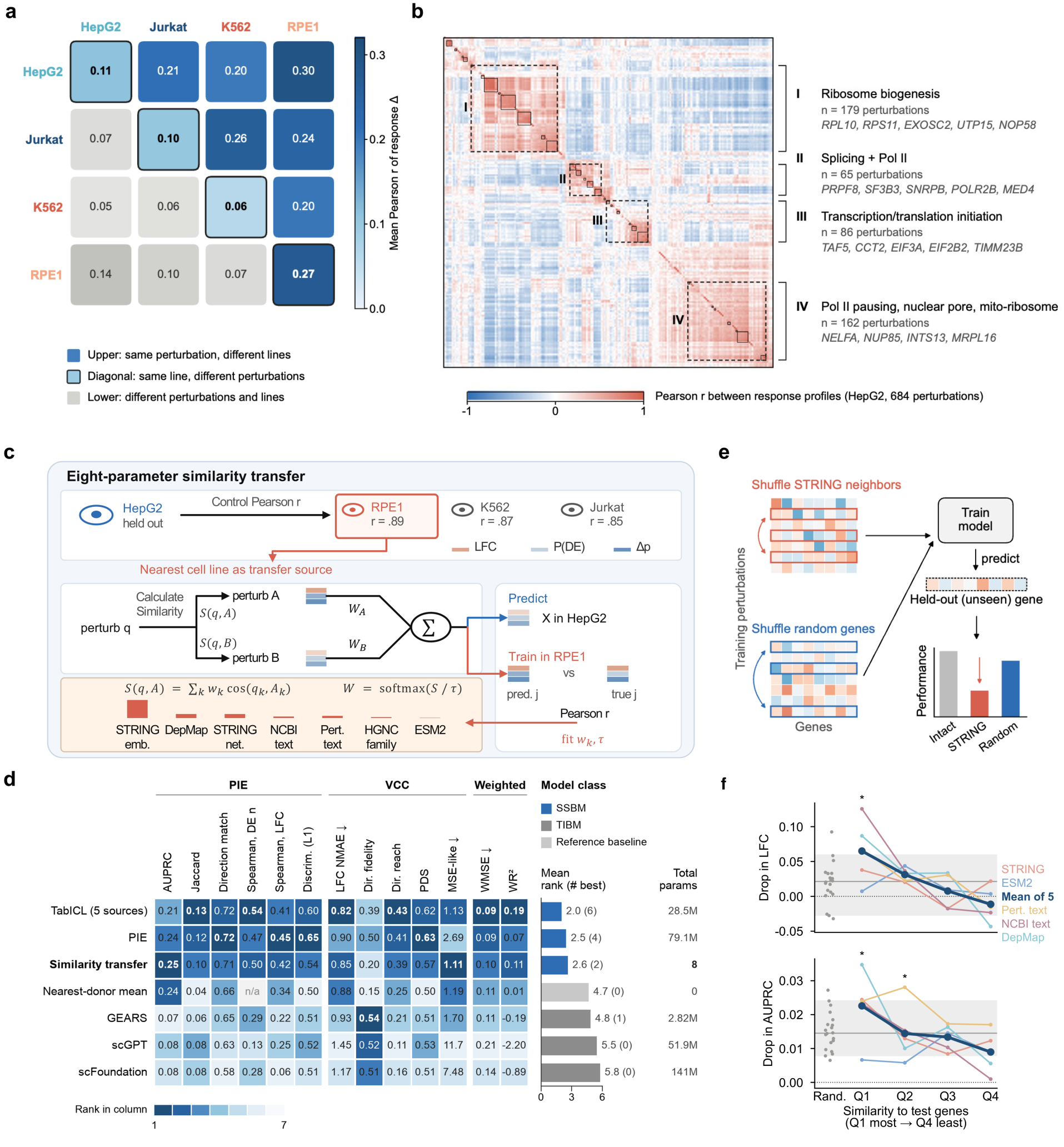
| Functionally related perturbations elicit similar responses within a cell line, enabling similarity-based transfer to rival leading models. **a**, Mean Pearson r of response Δ between the four cell lines. **b**, Response correlation of 684 HepG2 perturbations ordered by hierarchical clustering; thin boxes mark the 31 clusters and dashed boxes the four functional classes. **c**, Similarity transfer: the nearest donor is chosen by control expression, perturbation similarity is a weighted sum of seven prior similarities, and softmax weights average the measured responses of donor perturbations; the seven source weights and the temperature are fitted inside the donor, giving eight learnable scalars. **d**, Thirteen metrics (four-fold means) for unseen cell lines with unseen perturbations. Parameter counts include frozen and trainable pretrained weights, but not fixed knowledge inputs or the models that generate them. Bold marks the best value in each column; M, million. **e**, Design of the training-response shuffle. **f**, Drop in Spearman LFC (top) and Binary AUPRC (bottom) of PIE on the 386 HepG2 test perturbations after shuffling the responses of training perturbations grouped by their similarity to the test set (Q1-Q4; ordered from most to least similar). Grey dots, 20 random gene groups, with the 5–95% range shaded; asterisks mark drops exceeding all 20 random groups.

Of the 31 clusters, 17 were dominated by a single gene family, whereas four contained genes from multiple families but were densely connected in STRING (Fig. 4b; Supplementary Fig. 9c). These perturbation groups also retained high within-cluster response correlations in the other three cell lines (Supplementary Fig. 9b). Thus, perturbation-response similarity was associated with known gene-family and protein–protein interaction relationships and was conserved across cell lines.

We next asked whether directly transferring measured responses from similar perturbations could match existing models in the more challenging setting of jointly unseen cell lines and perturbations (Fig. 3b and Fig. 4c). We developed a similarity-based approach that combines seven types of gene-similarity prior—ESM2 embeddings, STRING embeddings, STRING network scores, DepMap gene-effect profiles, HGNC gene families, perturbation descriptions and NCBI gene summaries—using only eight learnable scalar parameters (one weight per prior and a single log-temperature) to identify and leverage similar observed perturbations for each query perturbation.

The model first selects the donor cell line most similar to the target cell line based on control expression, and then transfers a weighted mean of the donor’s measured perturbation responses. The weights are determined by seven fixed gene-similarity priors, combined using seven fitted source logits and a temperature parameter (Methods). These parameters are fitted using leave-one-out prediction within the donor, without access to responses from the target cell line or to perturbations held out globally. The resulting weights are used consistently to generate continuous expression responses, log₂ fold changes and DE scores (Fig. 4c).

Across 13 metrics, excluding the duplicated Jaccard metric, TabICL, PIE and similarity transfer had similar mean ranks (2.0, 2.5 and 2.6, respectively), ranking first on 6, 4 and 2 metrics, respectively (Fig. 4d); differences among the three were within the fold-to-fold variation. Thus, direct similarity-based transfer achieved performance comparable to PIE and TabICL, despite using only eight fitted parameters.

For comparison, Fig. 4d reports the total parameter counts of the other models, including pretrained backbones: 79.1 million for PIE, 28.5 million for TabICL, 2.82 million for GEARS, 51.9 million for scGPT and 141 million for scFoundation, compared with eight fitted scalar parameters in the similarity-based approach.

To test whether models rely on this perturbation similarity, we stratified training perturbations by their maximum similarity to HepG2 test perturbations, separately for each of five knowledge sources, shuffled the perturbation responses within each similarity group, and retrained PIE separately for each source (Fig. 4e). Averaged over the five knowledge sources, shuffling the most similar quartile (Q1) reduced Spearman LFC by 0.065 and Binary AUPRC by 0.023, whereas shuffling the least similar quartile (Q4) had negligible effect (changes of −0.011 and +0.009, respectively; Fig. 4f). TabICL showed the same decline from Q1 to Q4 in Spearman LFC, although its Q1 drop remained within the range of the random groups (Supplementary Fig. 10). Thus, PIE relied on the responses of the most similar training perturbations, and TabICL showed a consistent but weaker dependence. Together with the performance of similarity transfer, these results indicate that the data contain enough similarity for transfer alone to reach current scores. Combined with the cell-line ablations, they suggest that current models leverage similarity both between perturbations and between cell lines rather than learning generalizable cellular state transitions.

## Discussion & Future Development

Here we asked why models that receive measured response summaries as inputs have come to lead perturbation-prediction benchmarks. The sequencing platform proved to be one source of heterogeneity that affects training: the same perturbations in the same cell line yielded largely different sets of differentially expressed genes on two platforms, and replacing the platform of the training data alone reduced predictive performance. Datasets also differ in donor and batch, in knockdown efficiency and in sequencing depth, and such sources are likely to compound as data from different laboratories are pooled. We reason that heterogeneity on this scale makes it difficult for a model to learn the intracellular regulatory relationships on which generalisation depends, and hence to predict responses for unseen perturbations in unseen cell lines. The similarity present in the data, by contrast, favours models that receive these statistics directly. Current models recover the response component shared across cell lines well but capture only about 30% of the reproducible cell-line-specific residual, and transferring measured responses between similar perturbations, with eight fitted scalars and no model of the cell, matched the leading models across 13 metrics. Taken together, heterogeneity across datasets constrains every model, limiting both training at scale and the prediction of cell-line-specific responses, whereas the similarity already present in the data offers an easier route to high scores for the models that can use it directly.

The platform result is not a deficiency of Flex. Its probe panel is designed to dampen signal from highly expressed and mitochondrial protein-coding genes, redirecting capacity towards transcripts that reverse-transcription chemistries sample poorly^28^, and our results follow this design: genes covered by a single probe pair were concentrated among the 3′- and 5′-preferred genes, whereas Flex-preferred genes carried more probe pairs and were longer, with lower exon density and shorter mRNA half-lives. Flex therefore spends its probe capacity on transcripts that earlier chemistries recovered poorly, and detected more genes than 5′ at comparable sequencing depth, consistent with the higher gene and UMI detection reported for Flex in fixed clinical material^29^. For single-cell profiling this is an advantage; for perturbation labels it means that combining Flex with 3′ or 5′ data introduces a different set of differentially expressed genes. Normalisation should therefore account for the platform rather than for depth and detection alone, and the platform could be supplied to models as an explicit input.

Models showed limited ability to predict cell-line-specific responses, with the highest partial correlation reaching only 0.176 against an estimated reproducibility ceiling of 0.60. Even apparent success in predicting such responses may reflect the availability of similar cellular contexts in the training data. For MAT2A, a strong response was predicted only after another MTAP-deleted cell line was included in training. Similarity in control expression profiles alone could, in principle, support such transfer without knowledge of the synthetic-lethal interaction between MTAP and MAT2A. Predicting this dependency in the absence of a similar training example may require a model to connect the genomic alteration to its metabolic consequences. For instance, genomic information could reveal the deletion of MTAP, while metabolic networks could link the resulting accumulation of methylthioadenosine to partial inhibition of PRMT5 and the consequent increase in dependence on MAT2A for S-adenosylmethionine production. Recent efforts to incorporate DNA sequence information into perturbation prediction, such as STRAND^30^, represent a step in this direction. We argue that integrating multimodal biological information across different levels of cellular organisation is essential to building virtual cells that capture the mechanisms governing cellular behaviour.

It would be wrong to read the eight-parameter result as showing that transfer is biology-free: the priors it weights, which include protein interaction networks, gene families and protein language-model embeddings, are themselves biological knowledge. That so simple a method, built on these priors and on the similarity already present in the data, reaches the scores of the leading models shows on the one hand that such prior knowledge is informative, and on the other that those models may not be capturing intracellular mechanisms either. If models are to learn better intracellular networks, their prediction of the cell-line-specific component has to be evaluated in its own right, and more generally the field needs evaluation that is biologically grounded. Two changes would help: reporting the shared and context-specific components of a response separately, as we do here, and scoring models on gene sets defined by their biological relationship to the perturbation, such as the documented targets of a perturbed transcription factor or the members of the pathways it acts in; gene selection is already known to change which model ranks first^31^. A model such as GEARS could then be credited for recovering part of a regulatory network even where its overall score remains below that of transfer.

In summary, we have characterised an emerging trend in perturbation modelling and defined the class of models behind it: architecturally diverse, but alike in receiving measured response summaries as inputs, and successful because the data contain enough similarity for transfer to work. Heterogeneity, of which the sequencing platform is one controllable source, helps explain why models that forgo this information have struggled to surpass simple baselines. We also offer an evaluation perspective that separates what a model transfers from what it infers. Future progress in the field will depend less on exploiting similarities already present in data and more on generating consistent perturbation measurements and providing models with the information needed to capture cellular mechanisms. Evaluation should place greater emphasis on context-specific responses, assessing models’ ability to predict these components separately from their ability to capture shared response patterns.

## Limitations

Our analysis has several limitations. First, the cross-platform dataset pairs differ in more than the platform, and the DE overlap between CD4⁺ T measurements that differ in donor, sequencing lane, cell subset or stimulation state is itself limited (median Jaccard 0.078–0.164), although random half-splits within one platform overlap considerably more (0.316 in Flex and 0.146 in 5′; Supplementary Fig. 2a, b). The platform therefore accounts for part, not all, of the difference.

Second, the separation of shared from specific responses depends on the cell lines that remain in this panel: the shared component is defined operationally, as the mean measured response of the other three lines, and that need not coincide with a biologically universal response.

Third, although similarity transfer alone reaches state-of-the-art scores, we have not shown that current models learn nothing beyond similarity transfer; a score that transfer can also reach does not establish how a given model arrives at it.

Finally, the prior knowledge our similarity-transfer model uses is biologically informative, and we took it predefined rather than learning it: the seven fixed similarity tables are not counted among the eight scalars.

## Data and code availability

The public dataset sources are listed in Table 1 and Methods. Analysis code, plotting scripts and figure source data will be released upon publication https://github.com/GUOSHU-COOL/why-summary-statistic-models-lead-perturbation-prediction.

## AI use statement

The first draft and initial proofreading of the manuscript were done by the authors. AI assistance was used for writing analysis code and drawing figures; the authors were responsible for judging the plausibility of results and for designing the positive and negative control experiments. AI was involved in translation and language editing.

## Methods

### Datasets and preprocessing

We analysed the eight CRISPRi Perturb-seq datasets in Table 1. Descriptive and platform analyses started from the authors’ released integer RNA counts and perturbation annotations and used one common preprocessing procedure for all eight datasets: cells with at least 2,000 UMIs and at least 2,000 detected genes, and, where a mitochondrial fraction was recorded, less than 20% mitochondrial reads, were retained, and perturbations with at least 30 remaining cells were analysed. Steps specific to a dataset are described under that dataset. Four-cell-line prediction used the published PIE Replogle–Nadig preprocessed responses, DE labels and fixed splits on 6,642 genes; these were produced by the PIE pipeline (5 CPM gene filter and knockdown-based filtering, without the cell filter above). Gene identities were harmonised with Ensembl identifiers and curated HGNC aliases. Genes were aligned to the 18,533-gene set of the 2026 Virtual Cell Challenge. The CD4⁺ T Flex versus 5′ comparisons used all 18,533 genes, which are all present in the 5′ data, and the K562 comparison used 7,621 of them (core genes). DE for Table 1 was run on each dataset’s own genes, and the four-cell-line prediction used the 6,642 genes of the published PIE Replogle–Nadig data. Common DE settings are described below.

### Replogle K562^3^

A CRISPRi Perturb-seq screen of essential genes in K562, a chronic myeloid leukaemia cell line. We used the essential-gene 10x 3′ screen from Figshare (doi:10.25452/figshare.plus.20029387.v1) for cross-cell-line prediction, descriptive analyses and comparison with VIPerturb K562. The primary 3′–Flex comparison used their 7,621 shared core genes.

### Replogle RPE1^3^

A CRISPRi Perturb-seq screen of essential genes in hTERT-RPE1, a non-transformed retinal pigment epithelial cell line. The hTERT-RPE1 10x 3′ count matrix was obtained from the same Figshare release. The released matrix contains 8,749 genes, so UMIs and detected genes were counted on this subset. It supplied the RPE1 context for four-cell-line prediction, shared/specific response decomposition, dataset-characteristic and cis-effect analyses.

### Nadig HepG2^4^

A CRISPRi Perturb-seq screen in HepG2, a hepatocellular carcinoma cell line. We used the HepG2 CRISPRi 10x 3′ release from GEO GSE264667. The released matrix contains 9,624 genes, so UMIs and detected genes were counted on this subset. HepG2 was treated as a separate context for prediction, response decomposition, clustering and similarity-transfer analyses.

### Nadig Jurkat^4^

A CRISPRi Perturb-seq screen in Jurkat, a T-cell acute lymphoblastic leukaemia cell line. We used the Jurkat CRISPRi 10x 3′ release from GEO GSE264667, retaining its own perturbation labels and control pool. The released matrix contains 8,882 genes, so UMIs and detected genes were counted on this subset. It supplied the Jurkat context for prediction, response decomposition and donor-composition analyses.

### **VCC2025 H1**^32^

CRISPRi Perturb-seq data in H1 human embryonic stem cells, released as the training set of the 2025 Virtual Cell Challenge. We used the H1 hESC 10x Flex data from the official VCC2025 training release for dataset-characteristic and cis-effect analyses. The training cohort was retained as released; validation and test cohorts were not pooled into these analyses. No mitochondrial fraction was available, so only the UMI and detected-gene filters were applied.

### VIPerturb K562^24^

A genome-wide CRISPRi Perturb-seq screen in K562 cells read out with the 10x Flex platform. The genome-wide filtered 10x Flex screen was obtained from Zenodo (doi:10.5281/zenodo.18460279). Counts were extracted from the RNA assay and the common cell filter, including the < 20% mitochondrial-read criterion, was applied; NO-TARGET cells served as controls. These data supported the K562 platform comparison and training-platform replacement.

### CD4⁺ T Flex^2^

A CRISPRi Perturb-seq screen in primary human CD4⁺ T cells from the Marson laboratory, read out with 10x Flex. We obtained the Marson laboratory Flex counts and annotations from the authors’ GSE314342-associated server, excluding author-flagged low-quality cells, retaining single-target cells and non-targeting controls, and then applying the common cell filter (including < 20% mitochondrial reads). The main platform comparison pooled resting cells from four donors; within-platform comparisons retained donor and stimulation strata. Genome-wide resting analyses sampled at most 100 cells per perturbation and 5,000 controls after filtering (seed 42); this cap was applied to this dataset only, whereas all other datasets used all retained cells.

### **CD4⁺ T 5′**^25^

A CRISPRi Perturb-CITE-seq screen in primary human CD4⁺ T cells, read out with 10x 5′ chemistry. GEO GSE278572 provided the Perturb-CITE-seq RNA matrix, guide calls and hashtag data. We retained single-guide cells with a maximum hashtag count ≥20 and a dominant-hashtag fraction ≥0.8, and used only Gene Expression features. The common UMI and detected-gene filter was applied; no mitochondrial fraction was available. The main comparison used resting Teff cells and 26 targets shared with Flex; lane, Teff/Treg and stimulation comparisons were analysed separately.

### Tahoe-100M^1^

A single-cell atlas of drug responses across many cancer cell lines pooled in the same wells. The supplementary drug-response comparison used Tahoe-100M responses from cell lines co-cultured in the same well and treated with the same compound and dose. This dataset was used for response-similarity analysis rather than the eight-dataset CRISPRi benchmark.

### U-87 MG controls^19^

U-87 MG is a glioblastoma cell line and one of the 2026 Virtual Cell Challenge test lines. The MAT2A donor-composition example used the released 2026 Virtual Cell Challenge U-87 MG control-expression snapshot and gene order. All three donor conditions used the same 272 supported queries; no measured U-87 MG perturbation responses were used for scoring.

### Differential expression and response statistics

DE was calculated with gpudge 0.7.0 using the Wilcoxon rank-sum test, CPM normalisation and filter_gene_min_cpm_cell = 1.0. Perturbations with at least 30 cells were compared with the corresponding non-targeting controls. P values were corrected by the Benjamini–Hochberg procedure, and FDR < 0.05 defined DE. The sign of log₂FC defined response direction.

### Data analyses

#### Platform agreement

Cross-platform agreement was measured by the intersection-to-union ratio of the two DEG sets and the fraction of shared DEGs with matching log₂FC signs. Effect sizes were ranked by absolute log₂FC within each perturbation, using genes detected on both platforms. The CD4⁺ T comparisons used the same DE settings for cross-platform pairs and within-platform half-splits, donors, sequencing lanes (1–4 versus 5–8), Teff versus Treg and resting versus stimulated cells.

#### Platform preference

We retained genes detected in at least 5% of cells on both platforms and ranked platform preference by the log₂ ratio of Flex to other-platform DE-detection share, with pseudocount 1. Features were summarised in ten preference bins; confidence intervals used 1,000 bootstrap resamples. Gene structure came from GENCODE v46, probe counts from the 10x Flex Human probe set v2.0.0, and K562 mRNA half-lives were also used as an approximation for CD4⁺ T cells. Associations used Spearman correlation; probe-count proportions at the two 20% extremes used Fisher’s exact test.

#### Cis effects

Using GENCODE v44 protein-coding TSSs, genes were grouped by target distance (0–5, 5–10, 10–50 and 50–100 kb), with 50 random trans-chromosomal genes per target as controls. Response correlations of neighbouring perturbation pairs were compared with 5,000 random trans-chromosomal pairs. The cis-only prediction assigned half the target log₂FC to genes within 5 kb and zero elsewhere; random-anchor controls were averaged over ten repeats.

#### Response similarity

Cross-cell-line correlations used the 638 shared perturbations and excluded the target gene. Different-perturbation references sampled 2,000 pairs in each of 100 draws. Response-strength tertiles used the smaller DEG count of each pair. Tahoe comparisons used the same drug and dose in cell lines co-cultured in the same well, with tertiles defined within each dataset. Frequent DEGs were ranked by the number of perturbations with FDR < 0.05 and |log₂FC| > 0.5; top-100 sets were compared by Jaccard. GO Biological Process enrichment used Enrichr^33^ with BH correction.

#### Response clusters

For 684 HepG2 perturbations with at least 50 non-target DEGs, target-gene Δ values were zeroed, each gene was centred across perturbations, and target values were zeroed again. Average-linkage clustering used 1 − Pearson correlation, a cut at 0.4 and a minimum of three members. Functional coherence used STRING experimental/database scores ≥700 and HGNC families^26,27^, with 2,000 neighbour permutations.

### Shared and cell-line-specific responses

The decomposition used 638 perturbations measured in all four Replogle–Nadig cell lines. Model comparisons intersected these with each fold’s test queries and supported gene panel, excluding the target gene. For target line c, perturbation p and gene g, the shared response was the mean measured response of the other three lines:

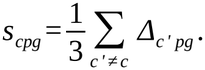

Measured and predicted responses were separately regressed on this shared vector by ordinary least squares across genes, with independently fitted intercepts and slopes. Hats denote model predictions and their fitted quantities:

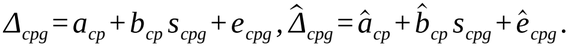

Overall accuracy, agreement with the shared response and specific partial correlation were defined by Pearson correlations across genes:

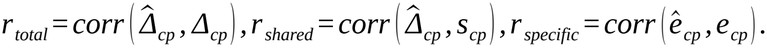

Separate regressions remove the common linear shared component before correlating residuals. The perturbation-mean reference has a zero residual, so its specific correlation is undefined. For Supplementary Fig. 7c, d, we first subtracted the mean across the 6,642 genes from each cell-line response vector and regressed the centred target response on the mean centred response of the other three lines. Explained variance was:

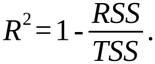

RSS is the residual sum of squares and TSS is the sum of squared centred target responses across genes. Strong responses had at least 500 target-line DEGs. Strength-stratified prediction reused the Fig. 3e scores and test pairs, averaging within lines and then equally across available lines. Genes were ranked by root mean square specific residual across the 638 perturbations; displayed bars show mean residuals. The split-half ceiling (Supplementary Fig. 7a, b) was computed from the released integer counts: within each cell line, the cells of every shared perturbation and of the control pool were assigned to two random halves, each half was normalised to CP10K and log1p-transformed, and the two half-responses were decomposed independently, each against the mean half-response of the other three lines taken from the same half, so that the two replicates share no cells. The Pearson correlation between the two half-residuals was averaged over ten random splits and corrected for half sample size by the Spearman–Brown formula, ρ = 2r/(1 + r); the reported ceiling is √ρ, the highest Pearson correlation a perfect prediction could attain against one noisy replicate. Correlating the residuals of different perturbations within a line gave a background of 0.027–0.180, and splitting cells by 10x gem group instead of at random gave a mean correlation of 0.320 versus 0.299, so neither a shared cell-line offset nor batch structure accounts for the reproducibility.

### Benchmark models

Models used the released Replogle–Nadig inputs and corresponding PIE splits. Predictions were aligned by cell line, perturbation and gene and scored on each model’s supported panel or a specified common intersection. Released-checkpoint inference and fitting on benchmark training data are distinguished below; prediction-to-DE conversion is described under Evaluation metrics and statistics.

#### PIE^15^

PIE combines prior biological features for contexts and perturbations with baseline expression and available training-response summaries. Perceiver-style cross-attention integrates these inputs to predict gene-wise DE probabilities, log fold changes and population-average expression shifts. For primary comparisons, we used the released Replogle–Nadig fold checkpoints selected by validation AUPRC, without parameter updates, retaining the released knowledge representations and 6,642-gene outputs. PIE was trained again for training-platform replacement, training-line ablation and response-shuffling experiments under the settings described below.

#### State^11^

State’s transition module combines control-cell profiles with perturbation embeddings and applies self-attention across cells to predict a treated population. We evaluated the four released ST-HVG-Replogle zero-shot checkpoints (one per held-out cell line: HepG2, Jurkat, K562 and RPE1) without updates on all 3,712 canonical queries and their 2,000-gene panel, and averaged scores over the four folds. Each perturbation used 256 fixed controls, processed as four sets of 64. The checkpoints’ broader training collections differed from the canonical PIE training split, so State is a released-checkpoint reference.

#### Stack^10^

Stack alternates attention over genes and over cells within cell-by-gene matrices to learn a contextual generative model. For perturbation prediction, measured cells exposed to the requested intervention guide generation of expression profiles from control cells in the target context. We used the released Stack-Large checkpoint without fold-specific pretraining or post-training. Prompts contained up to 128 perturbed cells from a permitted training context, with at least 32 required; queries used 256 fixed target controls and five generation steps. Scoring covered prompt-supported queries on 4,606 shared genes. Pretraining overlap with evaluation conditions was not established.

#### Rhaister-O^16^

Rhaister-O uses untreated population-average expression to infer gene-level response statistics in a new context. Its diagonal regression assigns each perturbation–gene pair an intercept and a coefficient linking the response to that gene’s baseline expression. We fitted the authors’ diagonal control-dependent regression and calibration modules separately in each held-out-line fold on the 6,642-gene panel, retaining the additive fallback. Calibration used 200 epochs and one model. The held-out line supplied control expression but no perturbed responses to fitting; evaluation required perturbations represented in the training responses.

#### TabICL^18^

TabICL is a pretrained transformer that infers numerical targets from a table of labelled examples and unlabelled query rows through in-context regression. Here, perturbation and control-context features define the rows, and the regression outputs represent components of the predicted gene-response statistics. We kept the released TabICL v2 regressor frozen and fitted training-fold scalers, PCA projections and support transformations using five PIE knowledge sources (ESM2, STRING-space, DepMap gene-effect, perturbation-text and NCBI-text embeddings), control-expression profiles and per-source missing-feature indicators. Each source was standardised and reduced to at most 128 principal components, NCBI-text token embeddings were mean-pooled, and a missing source entered as zeros. This adapter is our own implementation, not the TabICL pipeline of Palla et al. Separate component-wise regressors predicted Δ, log₂FC and −log₁₀(P), followed by inverse transformation and BH adjustment of reconstructed P values. The main configuration used 128 output components and eight estimators; the smaller reference used 32 components and one estimator.

#### GEARS^7^

GEARS encodes target-gene relationships with a Gene Ontology graph and background gene relationships with a co-expression graph. Graph neural networks combine these representations with the perturbation identity to estimate a gene-expression shift, which is added to a control-cell profile to obtain a perturbed cell. We trained GEARS from random initialisation on the three training lines using GO and training-derived co-expression graphs. Perturbed cells were paired with same-line controls, with at most 32 cells per context–perturbation pair. Training used batches of 64 for at most ten epochs; checkpoint selection minimised validation error on the 20 largest-response genes. Prediction used 128 fixed held-out controls.

#### scGPT^8^

scGPT learns contextual gene representations through transformer pretraining on single-cell expression data. For perturbation prediction, a control-cell expression profile and gene-level intervention indicators are passed to a fine-tuned model that estimates the resulting expression profile. We initialised from the whole-human checkpoint and fine-tuned all model parameters on the three training lines. Training retained at most 32 cells per context–perturbation pair and sampled 1,536 genes per batch, including targets. Batches of 64 ran for at most six epochs; checkpoint selection used validation error on the 20 largest-response genes. Prediction used 128 fixed held-out controls.

#### scFoundation^9^

scFoundation uses an asymmetric transformer encoder–decoder to learn contextual gene representations from single-cell expression. For perturbation prediction, representations of a control cell provide the gene features for a downstream response predictor, which reconstructs expression under the specified intervention. We kept the pretrained encoder frozen and trained a GEARS prediction head using cached 512-dimensional control-cell gene representations. Outputs retained the 6,642-gene panel, with zero encoder features for 191 unsupported genes. Training used batches of 32 for at most ten epochs, selected by validation error on the 20 largest-response genes; prediction used 128 fixed held-out controls.

#### CPA^6^

CPA uses an adversarial autoencoder to separate basal cellular state from learned perturbation and covariate effects. Given a cell’s expression profile and a requested experimental condition, it recombines those components in latent space and decodes the predicted perturbed expression. We trained the authors’ single-perturbation configuration from random initialisation on log-normalised expression, with a 32-dimensional latent space and cell line as a categorical covariate. Training used perturbed cells from the three donor lines and controls from all four lines. Early stopping limited training to 100 epochs. Deterministic predictions used 128 held-out controls and were restricted to seen perturbations.

#### Lingshu-Cell^12^

Lingshu-Cell is a conditional generative model that samples transcriptomes by iteratively filling masked expression tokens through discrete diffusion. Cell-identity and perturbation embeddings specify the requested condition, producing a population of simulated cells from which response statistics can be computed. We used the frozen 85-million-parameter perturbation checkpoint to generate 32 cells per supported perturbation and 500 non-targeting controls, supplying an empty CLUE file. Scoring was restricted to supported conditions and genes. Because pretraining included the benchmark cell lines, this was a supplementary pretrained-model reference.

#### CellGemma^17^

CellGemma formulates perturbation prediction as autoregressive generation of signed gene-token sequences, conditioned on a baseline cell representation, a perturbation description and an empirical response reference. The generated sequence represents residual changes relative to that reference, which a reconstruction decoder converts into continuous expression predictions. The frozen cross-context adapter received highly expressed target-control genes and a perturbation description, with temperature 0.7 and one sample per query. Signed gene rankings were decoded to continuous responses using representations and response means from the other three lines. It was a supplementary pretrained reference; the native-reference variant additionally used target-line response information. Text-list membership was not treated as BH-controlled significance.

### Control mean

This reference predicts zero perturbation effect for both Δ and log₂FC.

### Other-context same-perturbation mean

For seen perturbations, this reference averages matching measured responses from the other lines. Available donor rows can extend beyond the canonical training split. DE calls require significance in at least half the available donor lines; ranking uses their mean −log₁₀ adjusted P value.

### Donor-training means

For globally unseen perturbations, we average canonical training responses in the selected nearest donor or across all three donor lines. Each reference gives the same prediction for every query perturbation.

### Target-context mean (oracle)

This reference averages measured responses of other perturbations in the target line, excluding the query. It is an oracle because it uses target-line perturbed responses.

### Model combinations

Rhaister-O + PIE, Rhaister-O + TabICL and the three-model combination used equal-weight, gene-wise averages of aligned Δ and LFC predictions. DE outputs used mean within-response rank percentiles and the union of significant sets. These exploratory combinations were scored after averaging predictions.

#### Eight-parameter response transfer

The donor d was selected using Pearson correlation of mean log1p control expression between the target c and each training line:

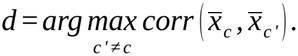

For query perturbation p and measured donor perturbation q in the donor set Qd, seven fixed priors described similarity. ESM2^34^, STRING embeddings, DepMap^35^, NCBI text and perturbation text used centred embedding vectors v and cosine similarity:

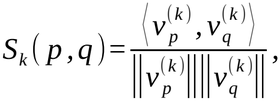

Multiple NCBI representations were averaged per gene. Embeddings were centred over covered donor-training and query genes, then L2-normalised; missing similarities were zero. This used query prior features but no query response. HGNC family-ID sets F and STRING v12 network scores supplied the remaining priors, with zero similarity for missing families or network edges:

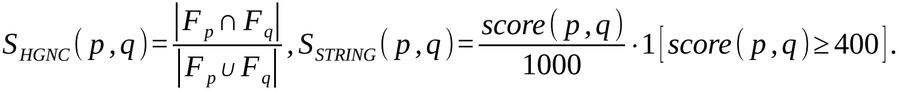

Seven source logits defined non-negative weights summing to one and a combined similarity:

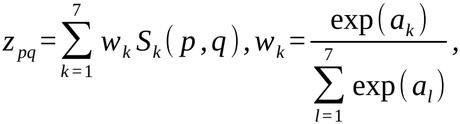

A positive temperature, parameterised as the exponential of one fitted scalar, converted similarity to softmax transfer weights over available donor perturbations:

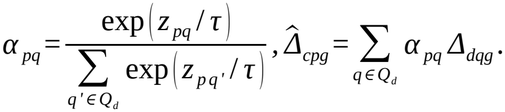

The seven logits and log-temperature were fitted only by leave-one-out prediction within the donor, masking each query’s own response and excluding globally held-out perturbations. Adam used learning rate 0.05 for 400 steps, logits initialised at zero, temperature 0.05 and seed 0; the objective maximised mean Pearson LFC correlation. The same weights averaged Δ, LFC and donor DE indicators; LFC weights were renormalised over non-missing values per gene. The resulting DE score is a weighted significant fraction, not a calibrated target-line probability. The nearest-donor mean instead weights every donor training perturbation equally.

#### Evaluation design and training interventions

Four folds held out HepG2, Jurkat, K562 and RPE1 in turn, with 867, 978, 884 and 983 unseen-line queries. The jointly unseen task excluded test-perturbation responses from all training contexts and contained 386, 461, 430 and 470 queries. PIE, GEARS, scGPT and scFoundation reused the corresponding fold checkpoints; the five-source TabICL adapter reused its support and fitted transformations. Rhaister-O, CPA, State and Stack were excluded from strict jointly unseen evaluation because the evaluated interfaces required an observed query response or a learned perturbation identity.

Cross-platform scoring kept K562 predictions fixed and changed the DE reference between Replogle 3′ and VIPerturb Flex on 249 perturbations and 1,422 genes. Training-platform replacement used matched K562 perturbations and held out each remaining 3′ line. PIE was retrained, Rhaister-O refitted, and the five-source TabICL adapter rebuilt its support, per-source PCA and scalers with frozen model weights; cell-based models were retrained under the corresponding settings. PIE training-line ablation removed one donor at a time; response shuffling replaced one similarity quartile’s training responses within each line, with 20 random-group controls. These PIE interventions used 5,000 steps and validation-AUPRC checkpoint selection, with one run per condition. The same intervention types were applied once each (seed 42) to Rhaister-O, TabICL, GEARS and scGPT.

The MAT2A example compared RPE1/HepG2 donors with the addition of Jurkat for K562 and U-87 MG queries or K562 for Jurkat queries. U-87 MG queries also included a four-donor condition with both Jurkat and K562 added to RPE1/HepG2. PIE reused donor-condition checkpoints; Rhaister-O and the five-source TabICL adapter (128 components, eight estimators) used the corresponding training responses. Predicted strength ranked perturbations by decreasing predicted DEG count within each query set, with average ranks for ties:

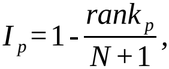

N is the query-set size; higher scores indicate more predicted DEGs relative to other queries. Calls used PIE DE probability >0.5, Rhaister-O predicted FDR <0.05 or TabICL BH-adjusted P <0.05. U-87 MG used 272 common supported queries in all three donor conditions. Adding a donor also increased training-data volume; these ranks describe predicted response strength rather than viability or prediction accuracy.

#### Evaluation metrics and statistics

The six PIE metrics were binary AUPRC, DE-set Jaccard, direction match, Spearman DEG-count correlation, Spearman LFC and L1 discrimination score. Five additional VCC-style metrics from the archived cell-eval implementation were LFC normalised absolute error, direction fidelity, direction reach, cosine perturbation discrimination and normalised squared Δ error. These used raw scores without official challenge calibration. Two response-weighted metrics followed Miller et al.: weighted mean squared Δ error and weighted R², restricted to perturbations with at least ten measured DEGs. Weights were squared min–max-normalised two-sided z equivalents of adjusted P values. Using the control-referenced DE test makes this an approximation to the original definition.

Model-native response statistics were scored on supported gene panels. Generated-cell DE used the archived gpudge Wilcoxon adapter on linear CP10K expression, with additional normalisation disabled and mean-expression threshold 0.05 (5 CPM). Extended DE scores retained raw gpudge q <0.05 calls and gene order; they were not calibrated probabilities. Stack and State used 256 input controls as the DE reference; GEARS, scGPT, scFoundation and CPA used the full held-out control pool for DE and 128 prediction-input controls for continuous responses.

Per-perturbation metrics were averaged within held-out lines and then equally across available lines; DEG-count correlations and discrimination metrics used each fold’s query set. Fig. 4d ranks 13 unique metrics, omitting undefined values. Supplementary Fig. 8 ranks PIE, VCC-style and weighted groups separately, retains Jaccard in both applicable groups, and assigns undefined values the lowest rank. Parameter counts include frozen and trainable weights actually used, excluding buffers, fixed knowledge tables and the upstream models that generated them.

Unless stated otherwise, group comparisons were performed using two-sided Mann–Whitney U tests with Benjamini–Hochberg correction. Differences in mean response Spearman ρ (Supplementary Fig. 1c) were assessed using approximate two-sided centred bootstrap tests based on 20,000 gene-level resamples (seed 42), accounting for shared-gene dependence.

## Supplementary information

**Supplementary Figure 1.**
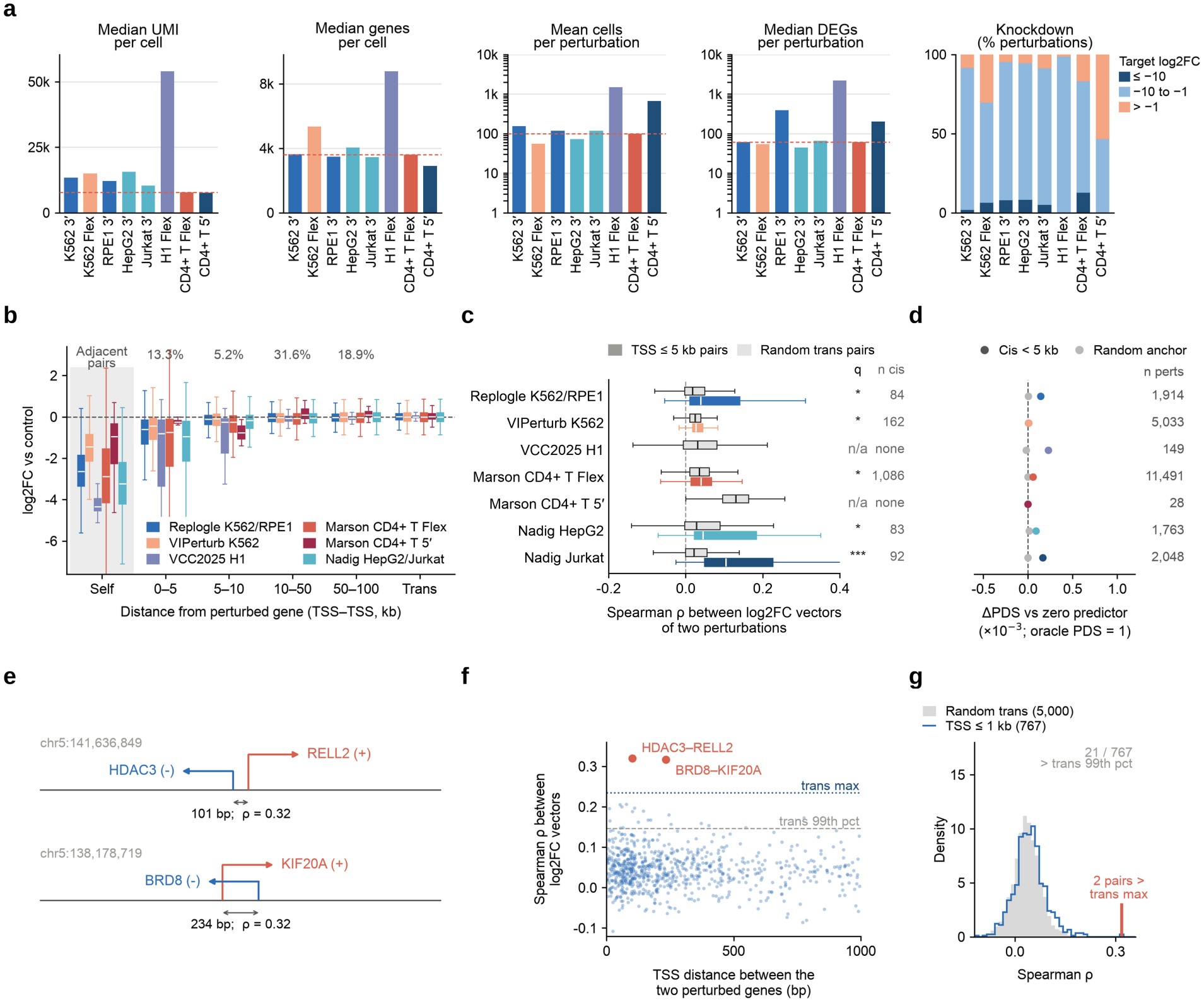
Dataset heterogeneity and similar responses to CRISPRi perturbations of neighbouring genes. a, Median UMIs and detected genes per cell, mean cells per perturbation, median number of DEGs and target knockdown across the eight datasets after common quality control. Knockdown classes use the gpudge log₂FC of the target gene (≤ −10, −10 to −1, > −1); the red dashed line marks CD4⁺ T Flex. **b**, log₂FC of the target and of surrounding genes binned by TSS distance, against a trans-chromosomal control. **c**, Spearman ρ between log₂FC response vectors for perturbation pairs with TSSs ≤ 5 kb apart and 5,000 random trans-chromosomal pairs per dataset. Boxes show medians and interquartile ranges; whiskers extend to the most extreme observations within 1.5 times the interquartile range. Outliers are omitted from display but retained in analysis. The n cis column gives the number of neighbouring pairs. The q column shows differences in mean ρ assessed by approximate two-sided centred bootstrap tests with 20,000 gene-level resamples, accounting for shared genes (Methods), with BH adjustment across the five estimable comparisons: *q < 0.05, **q < 0.01, ***q < 0.001; n/a, no neighbouring pairs available. **d**, PDS gain over an all-zero prediction (× 10⁻³; ground-truth PDS = 1) for predicting only cis effects within 5 kb, and for random anchors. **e**, Genomic arrangement of HDAC3–RELL2 and BRD8–KIF20A (GENCODE v44); arrows mark transcription start sites and the direction of transcription. **f**, **g**, Response ρ against TSS distance (**f**) and its distribution (**g**) for the 767 CD4⁺ T Flex pairs within 1 kb, against random pairs.

**Supplementary Figure 2.**
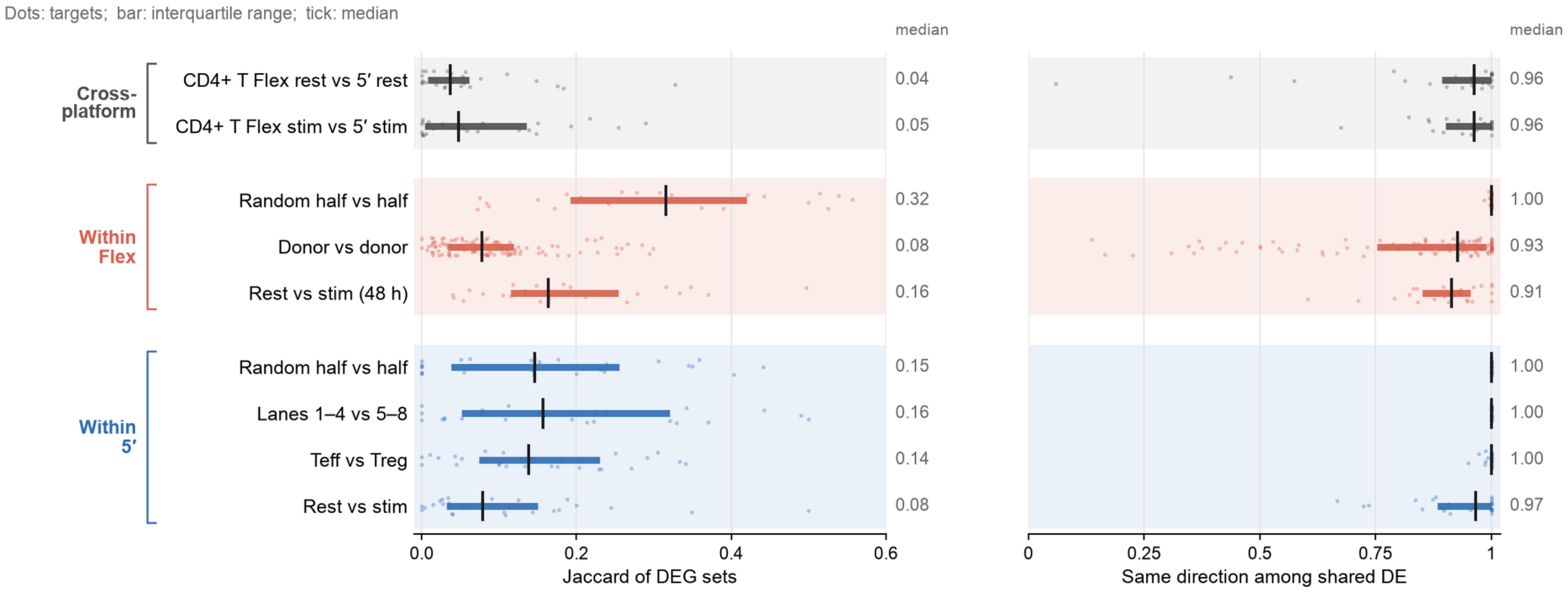
The cross-platform difference exceeds the within-platform sources of variation examined. a, b, DE-set Jaccard (a) and direction concordance of shared DEGs (b) in the CD4⁺ T data, comparing Flex versus 5′ with random half-splits, donors, sequencing lanes, Teff versus Treg, and resting versus stimulation within each platform. Dots denote targets, bars the interquartile range and vertical ticks the median. Cross-platform comparisons are shown separately for resting and stimulated cells.

**Supplementary Figure 3.**
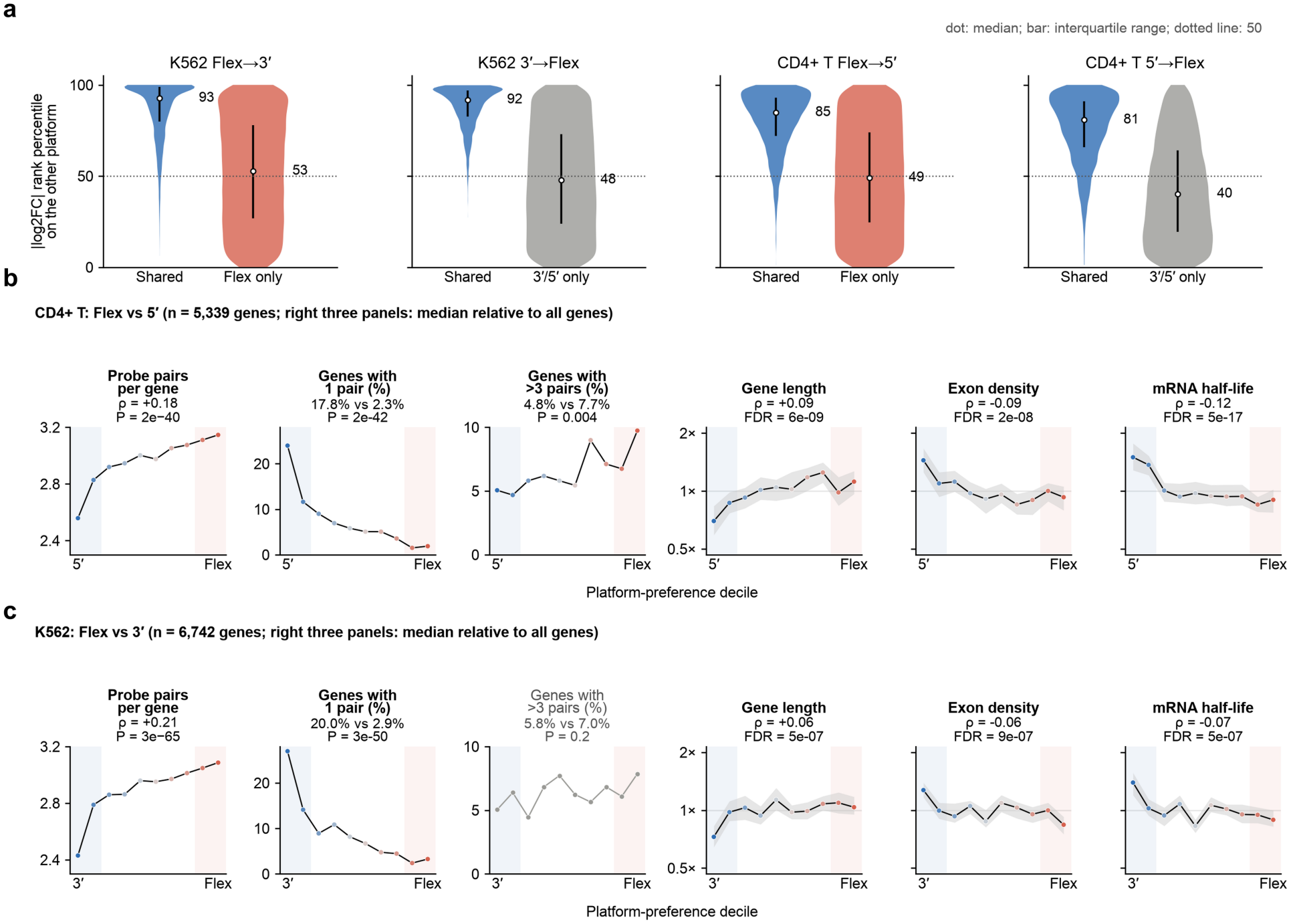
Genes detected on both platforms show the strongest effects, and platform preference is associated with probe design and gene characteristics. a, Rank percentile of |log₂FC| in the other platform for shared and for platform-specific DEGs; white dots are medians and black lines the interquartile range. b, c, Probe pairs, gene length, exon density and mRNA half-life across ten platform-preference bins in CD4⁺ T cells (Flex versus 5′, 5,339 genes with annotated probes) and K562 (Flex versus 3′, 6,742 genes with annotated probes); the last three are fold changes of the median relative to all genes. Probe counts are from the 10x Flex Human probe set v2.0.0. ρ, Spearman correlation with the preference score; fraction labels compare the 20% of genes at each end of the score (Fisher’s exact test); structural features are BH corrected, grey marks non-significant results and bands are bootstrap 95% confidence intervals.

**Supplementary Figure 4.**
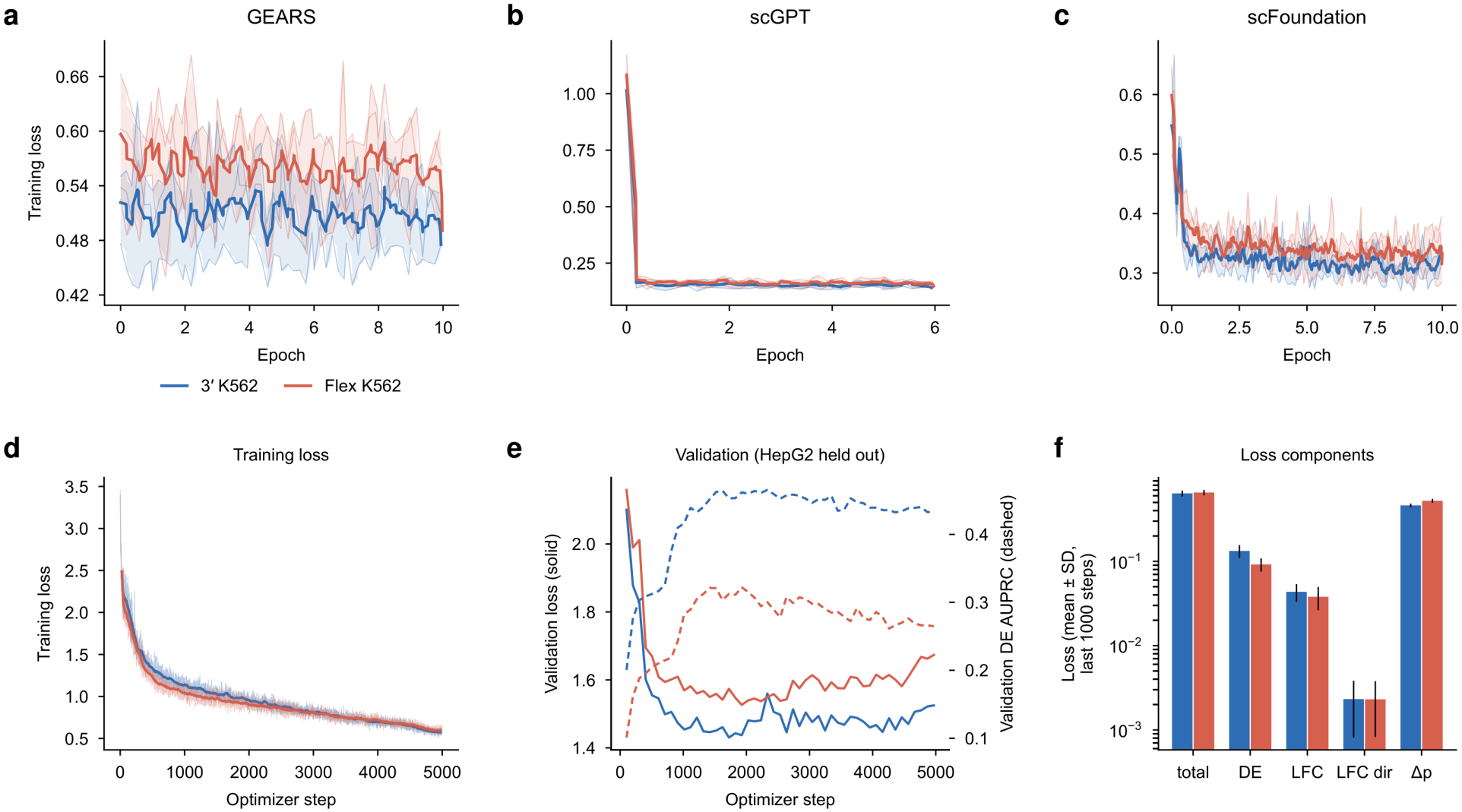
Training and validation loss after replacing K562 3′ training data with Flex data. a–c, Training loss for GEARS (a), scGPT (b) and scFoundation (c), with HepG2, Jurkat or RPE1 held out. Blue and red indicate K562 3′ and Flex training data, respectively. Thin lines show individual folds, thick lines their means, and shading the ranges across three folds. Fractional epochs account for differences in steps per epoch; losses are comparable only within each panel. d–f, PIE with HepG2 held out: training loss (d), validation loss (solid, left axis) and DE AUPRC (dashed, right axis) (e), and loss-component means ± step-level s.d. over the final 1,000 optimiser steps (f). Ranges and s.d. describe variation across folds and optimiser steps, respectively.

**Supplementary Figure 5.**
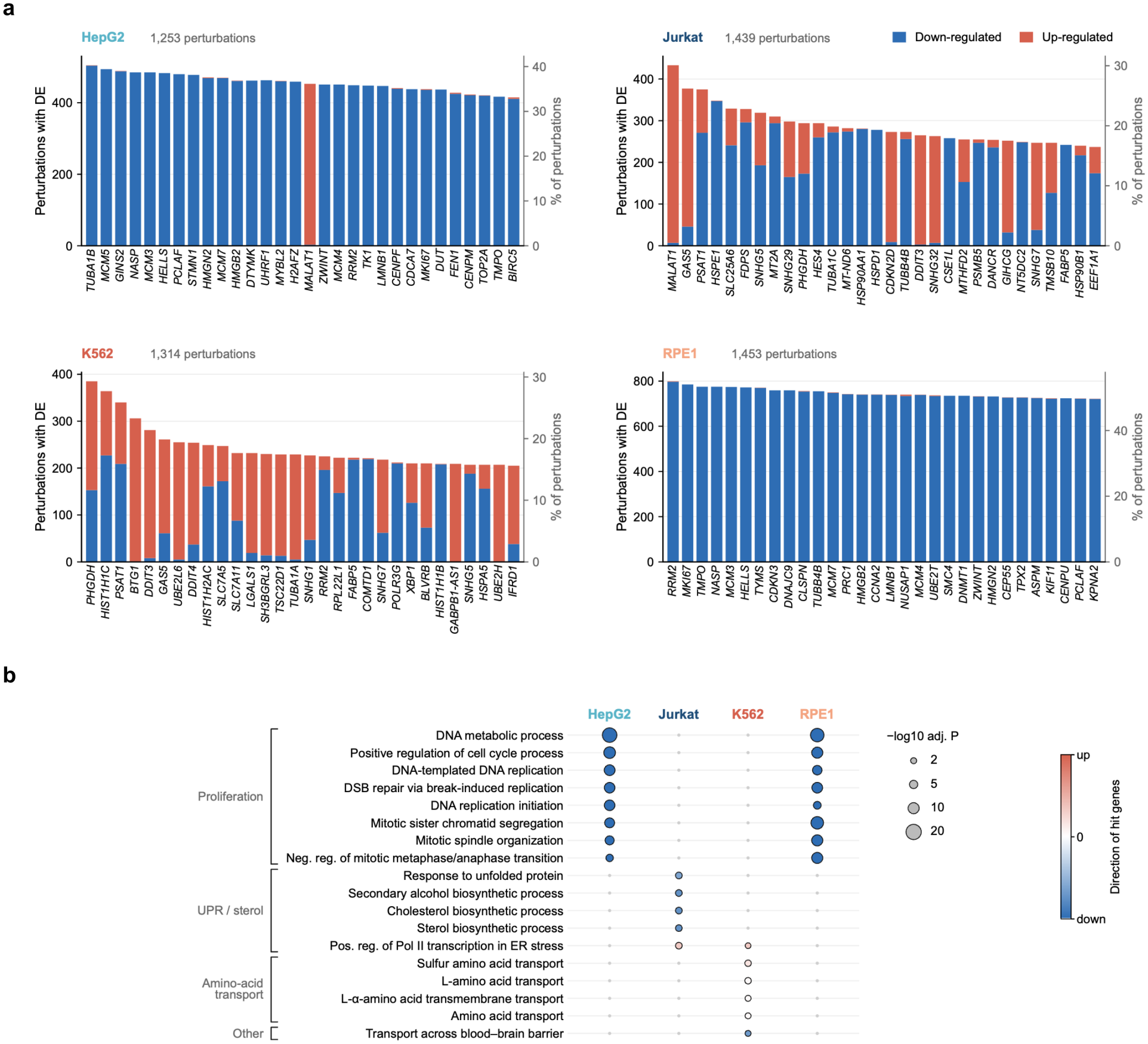
Comparison of frequently affected genes and enriched pathways across cell lines. **a**, The 30 genes called significantly DE (FDR < 0.05 and |log₂FC| > 0.5, target excluded) by the most perturbations. **b**, GO Biological Process enrichment of these genes in each cell line (Enrichr^33^, BH corrected); dot size is −log₁₀ adjusted P.

**Supplementary Figure 6.**
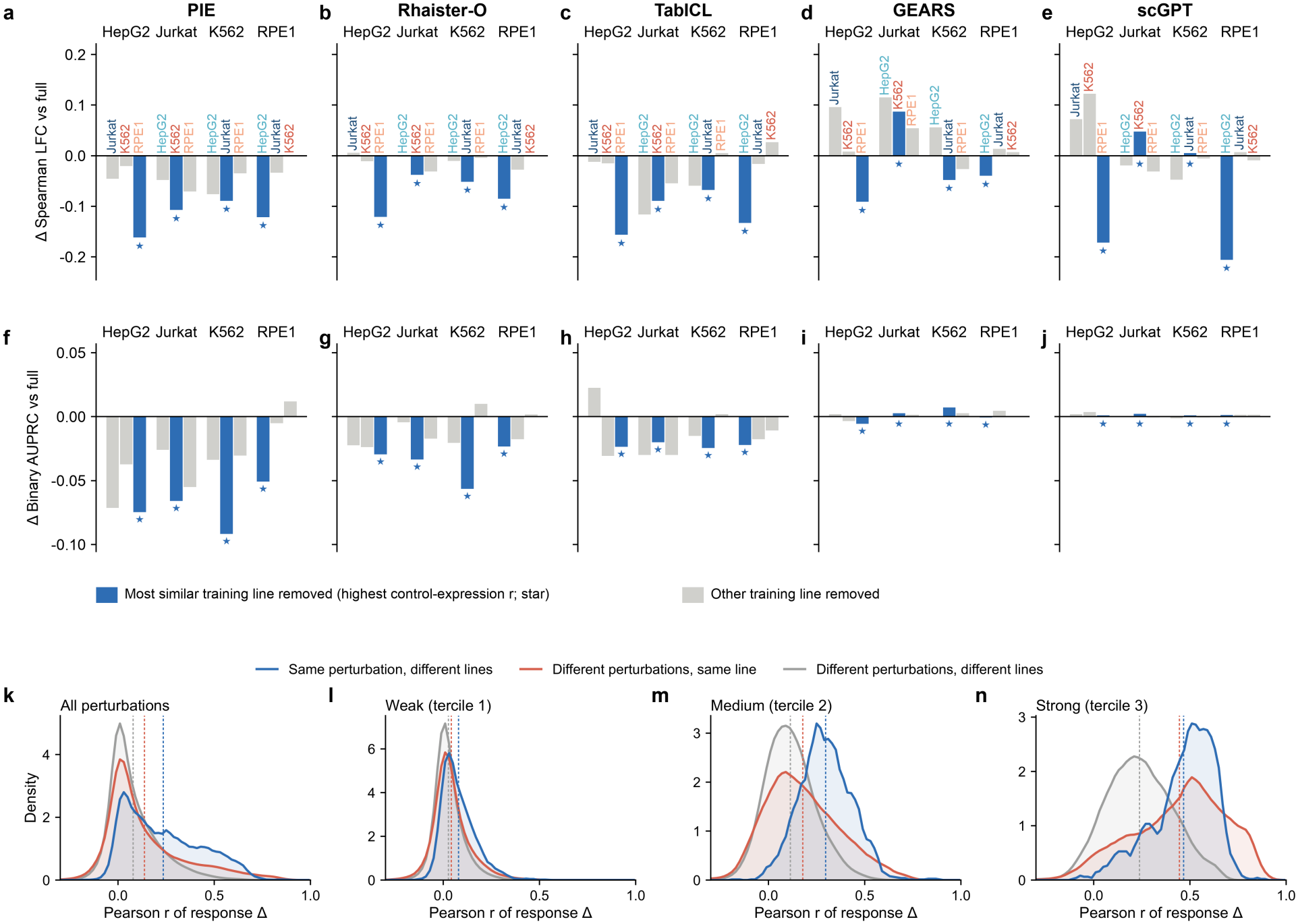
**The most similar training cell line contributes most across models, and response sharing rises with perturbation strength. a–e**, Change in Spearman LFC relative to training with all three training cell lines after removing one of them, in each of the four held-out folds, for PIE (a), Rhaister-O (b), TabICL (c), GEARS (d) and scGPT (e); blue bars with a star mark the removed line whose control expression correlates best with the held-out line. **f–j**, The same for Binary AUPRC. **k–n**, Distributions of response Pearson r for all perturbations (k) and by response-strength tertile (l, weak; m, medium; n, strong); vertical dashed lines are means.

**Supplementary Figure 7.**
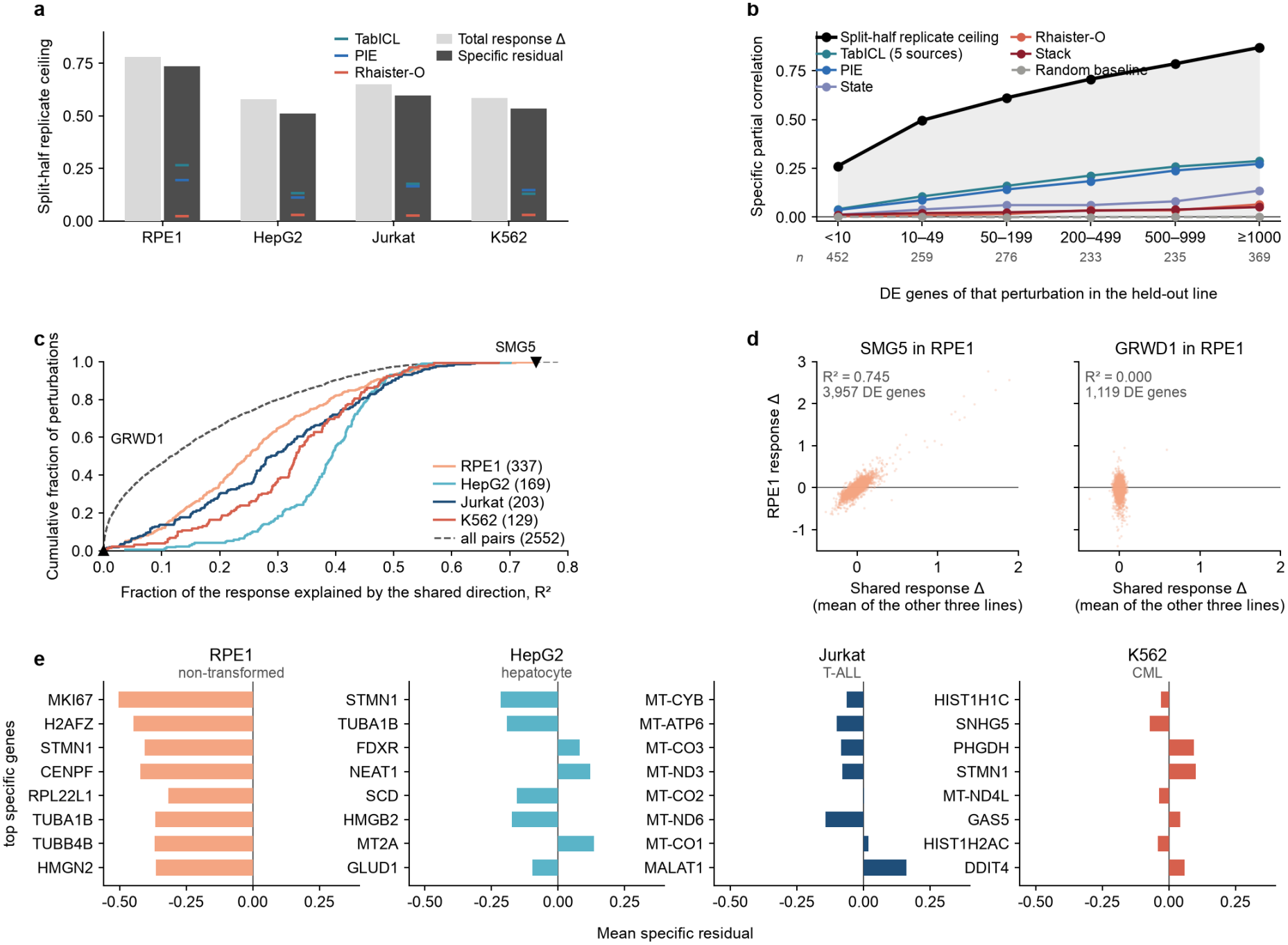
The cell-line-specific residual contains reproducible biological signals that current models capture poorly. a, Split-half reproducibility of the response in each cell line. The cells of every perturbation, and the control pool, were assigned to two random halves ten times, and each half was decomposed against the mean half-response of the other three lines from the same half. Bars give the ceiling √ρ, the square root of the Spearman–Brown-corrected correlation between the two halves, for the total response Δ (light grey) and for the cell-line-specific residual (dark grey); dashes give the specific partial correlation of each model in that line (Fig. 3e). a and b use the 1,824 cell-line–perturbation pairs scored in Fig. 3e. **b,** The ceiling of the cell-line-specific residual (black) and the specific partial correlations of the models, stratified by target-line DEG count, averaged within and then across available lines, using the Fig. 3e scores; n below the axis is the number of pairs in each bin. State is the four-checkpoint mean; TabICL uses five knowledge sources. **c,** Distributions of the variance explained by the shared direction (R²) for responses with ≥500 DEGs in the held-out line; the grey dashed curve includes all pairs. c–e use the 638 perturbations shared by the four cell lines. **d,** Gene-level responses to SMG5 and GRWD1 knockdown in RPE1 versus the other-three-line mean, illustrating high and low shared alignment, respectively; each perturbation has 6,642 genes and both axes are centred. **e,** Top eight genes per line ranked by specific-residual RMS across the 638 perturbations; bars show mean residuals. The lists were ranked separately in each line and the top-50 lists barely overlap (Jaccard 0.064–0.235).

**Supplementary Figure 8.**
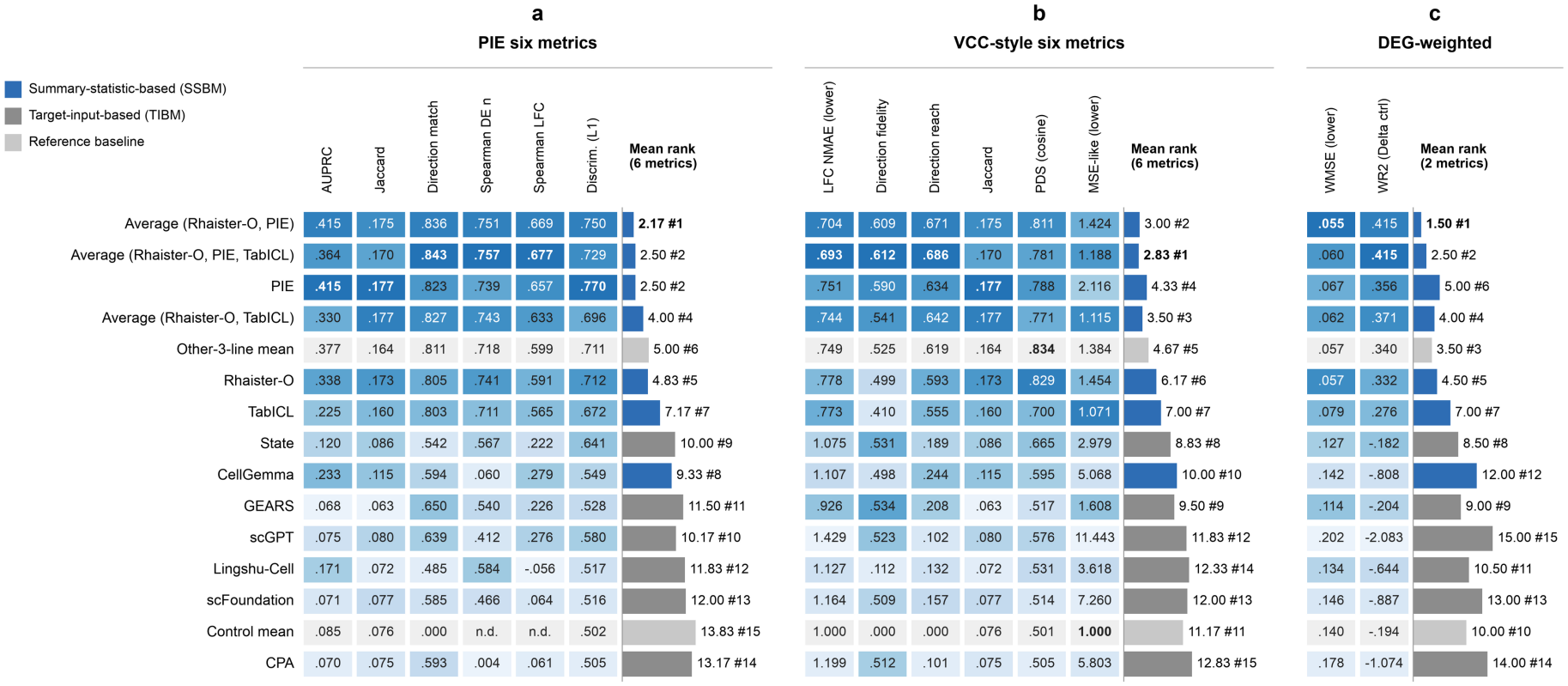
Averages of Rhaister-O and PIE, with or without TabICL, rank first in all three metric groups. Six PIE metrics, six VCC-style metrics and two DEG-weighted metrics, each with its own within-group mean rank. Fifteen models, combinations and references were ranked per metric after averaging unrounded over the folds available to each method; ties take the mean rank. The two Spearman correlations of Control mean are undefined (n.d.) and take the last rank only for ranking. TabICL uses five knowledge sources; State is the mean of four released zero-shot checkpoints on the 2,000-gene panel.

**Supplementary Figure 9.**
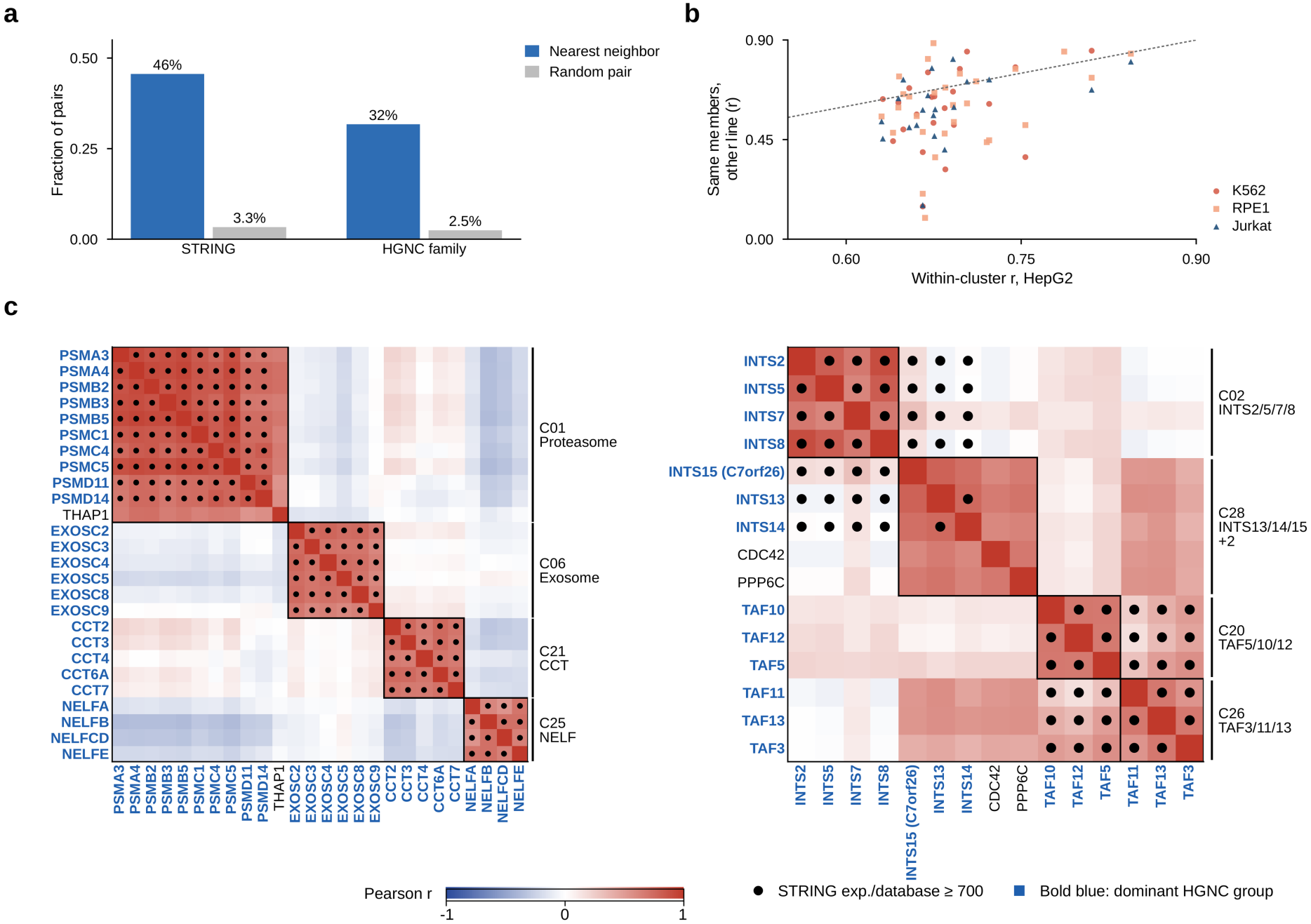
HepG2 perturbation-response clusters reflect functional relationships among genes. **a**, Fraction of perturbations whose nearest neighbour is a high-confidence STRING interactor or a member of the same HGNC family, against random pairs. **b**, Mean within-cluster r of HepG2 cluster members in K562, RPE1 and Jurkat against their value in HepG2. **c**, Two enlarged examples, showing the proteasome, RNA exosome and CCT/NELF clusters and the INTS- and TAF-related clusters; black dots mark pairs with a STRING experimental or database score ≥ 700 and bold blue the main HGNC family members of each cluster.

**Supplementary Figure 10.**
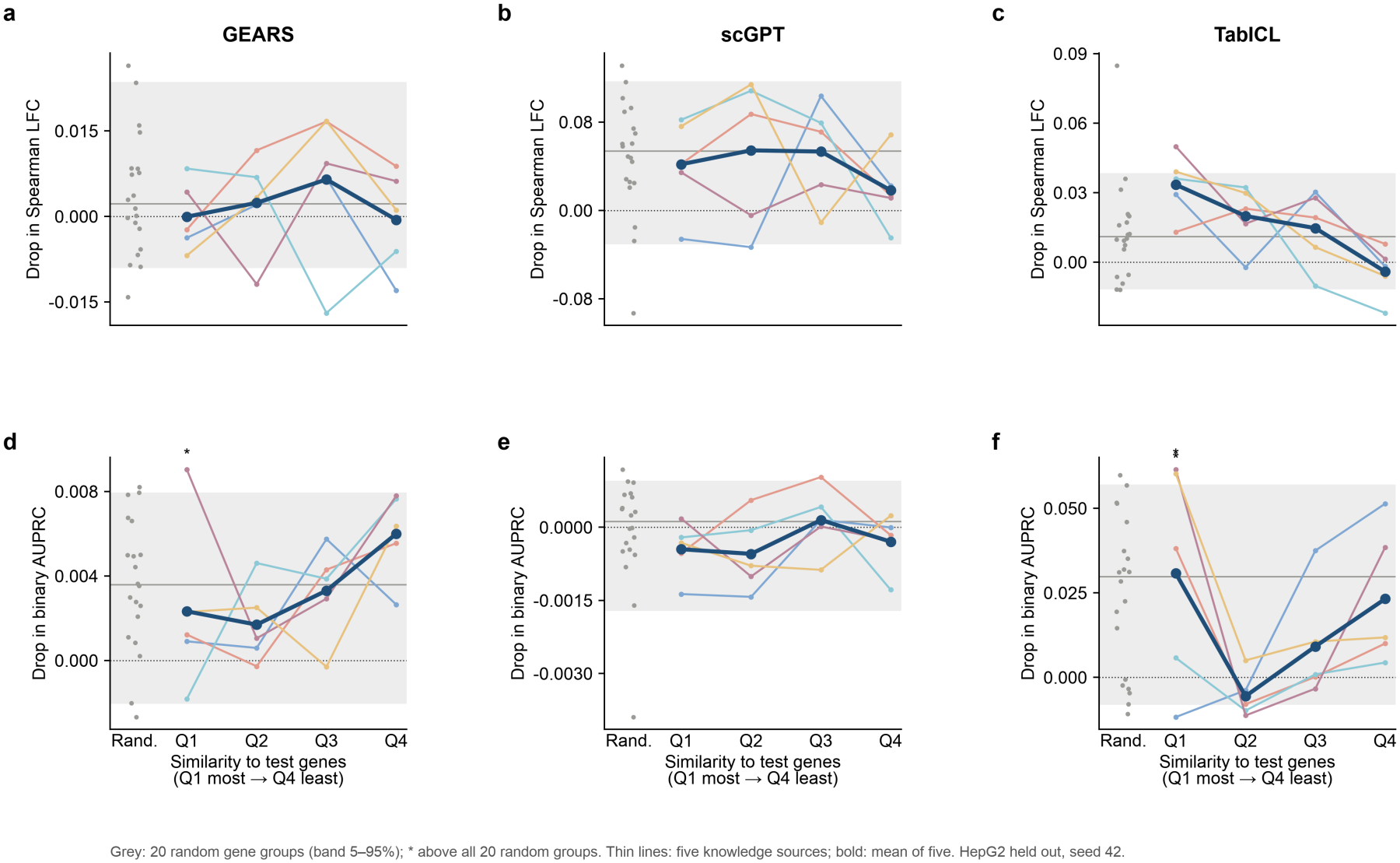
**Scrambling similar training responses does not consistently lower the performance of other models. a–c**, Drop in Spearman LFC for GEARS (a), scGPT (b) and TabICL (c) on HepG2 test perturbations after shuffling the responses of training perturbations grouped by their similarity to the test set under five knowledge sources (thin lines), as in Fig. 4f; bold line, mean of the five sources. **d–f**, The same for Binary AUPRC. Grey dots, 20 random groups, with the 5–95% range shaded; asterisks mark values exceeding all 20 random groups.

## Supplementary Experimental Results

### A.1 Sequencing depth, gene detection and knockdown efficiency across datasets

Datasets differ in biology and technology in ways that affect perturbation responses^4^, and the eight datasets differ in many properties besides the sequencing platform, which could confound the platform comparison. We therefore compared sequencing depth, gene detection and knockdown efficiency across the eight CRISPRi Perturb-seq datasets, which cover six cellular backgrounds and three 10x library sequencing platforms (3′, 5′ and Flex) and come from Replogle^3^, Nadig^4^, VIPerturb-seq^24^, the Virtual Cell Challenge H1 dataset^32^ and two CD4⁺ T datasets from the Marson laboratory^2,25^ (Table 1). Across the eight datasets, H1 had the most DEGs per perturbation, and the number of UMIs per cell and of detected genes varied widely (Supplementary Fig. 1a). H1 was supplied by the Virtual Cell Challenge^32^ as a high-quality dataset, which is consistent with its larger number of DEGs.

Within the CD4⁺ T cells, however, Flex detected more genes than 5′ (3,612 versus 2,891) at a similar sequencing depth (7,818 versus 7,670 UMIs per cell, the two lowest values of the eight datasets), consistent with previous reports that Flex detects more genes at a given sequencing depth^28^.

Knockdown efficiency is another important difference between datasets, because incomplete knockdown may bias which dosage-sensitive genes are called as differentially expressed^4^. Target repression was strong in the four 3′ cell-line datasets and in H1, where at most 8.8% of perturbations left the target above a log₂FC of −1, weaker in CD4⁺ T Flex (17.1%) and VIPerturb K562 Flex (30.6%), and weakest in CD4⁺ T 5′ (53.6%; Supplementary Fig. 1a). The weak knockdown in CD4⁺ T 5′ is a limitation of that dataset.

Together, sequencing depth, gene detection and knockdown efficiency differed across the eight datasets (Supplementary Fig. 1a).

### A.2 CRISPRi cis-repression spread

CRISPRi repression can spread along chromatin to neighbouring genes^36^, so knocking down one gene may in effect perturb its neighbours as well; neighbouring perturbations could then produce similar responses and a single-gene perturbation could in fact be a combination of several perturbations. Genes within 5 kb of the target were downregulated (Supplementary Fig. 1b). Across the five datasets with evaluable neighbouring pairs, the mean response correlation was 0.0911 for pairs with TSSs ≤ 5 kb apart and 0.0378 for random trans-chromosomal pairs (Supplementary Fig. 1c). Among 767 CD4⁺ T Flex pairs within 1 kb, only HDAC3–RELL2 (101 bp apart, ρ = 0.32) and BRD8–KIF20A (234 bp apart, ρ = 0.32) exceeded all 5,000 random trans-chromosomal pairs; in both, the genes lie on opposite strands with their start sites facing each other (GENCODE v44^37^; Supplementary Fig. 1e–g).

Because cis effects were used in a competition entry^38^, we tested predicting only the cis effect within 5 kb, which improved the discrimination score over an all-zero prediction by no more than 0.3 × 10⁻³ in any dataset (H1: 0.5052 versus 0.5050; Supplementary Fig. 1d); cis effects therefore contributed little to overall performance.

Together, neighbouring perturbations responded more similarly than random pairs, yet predicting cis effects contributed little to overall prediction scores (Supplementary Fig. 1b–g).

### A.3 Platform effect size compared with other sources of variation

To judge how large the platform effect is, we compared it with other sources of variation in the CD4⁺ T-cell data (Supplementary Fig. 2a, b). The median DE-set Jaccard index between Flex and 5′ (26 targets shared with Flex) was 0.037 (resting) and 0.048 (stimulated). These values were lower than those of every within-platform comparison: random half-splits (Flex, 0.316; 5′, 0.146), sequencing lanes (5′, 0.157), Teff versus Treg (5′, 0.138), donors (Flex, 0.078) and resting versus 48-h stimulation (Flex, 0.164; 5′, 0.079). Together, DEG sets agreed less between platforms than within the same platform across the conditions examined here (Supplementary Fig. 2).

### A.4 Platform-preferred DEGs and gene features

Because DEG sets differed between platforms, we asked which genes tend to be called on one platform but not the other, and whether this preference is related to how the platforms measure genes. Flex-preferred genes had more probe pairs per gene in the Flex v2 probe set (CD4⁺ T: ρ = 0.18; K562: ρ = 0.21). Genes with a single probe pair made up 2.3% and 2.9% of the 20% most Flex-preferred genes but 17.8% and 20.0% of the 20% most 5′/3′ preferred genes. Flex-preferred genes were also longer, had lower exon density and shorter mRNA half-lives; these associations were stronger in CD4⁺ T cells (|ρ| = 0.09–0.12) than in K562 (|ρ| = 0.06– 0.07). Together, platform preference was associated with probe design and gene features (Supplementary Fig. 3b, c).

### A.5 Biological interpretation of cell-line-specific residuals

To ask how much of each response is shared across cell lines, and whether the cell-line-specific residual is biologically interpretable, we used the mean measured response of the other three cell lines as the shared response and regressed measured and predicted responses on it separately across genes (Methods; Fig. 3d). The remaining residual is the cell-line-specific component.

The fraction of the response aligned with the shared direction varied widely between perturbations: among 838 cell-line–perturbation pairs with at least 500 DEGs in the target line, the median explained variance was R² = 0.311, ranging from approximately zero to 0.745 (Supplementary Fig. 7c).

In RPE1, SMG5 knockdown aligned closely with the other-three-line mean (R² = 0.745; regression slope, 1.337), whereas GRWD1 knockdown showed almost no linear alignment (R² ≈ 0; slope, 0.019) despite both producing more than 1,000 DEGs (Supplementary Fig. 7d).

The cell-line-specific residuals were biologically interpretable and differed between lines: RPE1 showed a prominent p53-associated response and the top-50 residual-gene lists overlapped little (pairwise Jaccard 0.064–0.235; Supplementary Fig. 7e).

The same specificity was evident for single genes: after GRWD1 knockdown in RPE1, the MKI67 response was −1.221, of which −1.185 was attributed to the cell-line-specific component and the shared contribution was negligible, so the response was almost entirely cell-line-specific.

Together, the decomposition separates responses dominated by shared signal from those dominated by cell-line-specific signal, and the residuals carry cell-line-specific biology (Supplementary Fig. 7c–e).

